# SPINE: A scalable distribution-aware eQTL mapping statistical framework for heterogeneous cellular differentiation systems

**DOI:** 10.64898/2026.12.24.776716

**Authors:** Suvo Chatterjee, Siddhant Meshram, Ganesan Arunkumar, Arindam Fadikar, Ming Li

**Affiliations:** Department of Epidemiology and Biostatistics, Indiana University, Bloomington, IN, USA; Department of Cell Biology and Physiology, University of New Mexico, Albuquerque, NM, USA; Decision and Infrastructure Sciences Division, Argonne National Laboratory, Lemont, IL, USA; Consortium for Advanced Science and Engineering, University of Chicago, Chicago, IL, USA

**Keywords:** Single-cell eQTL mapping, Pseudotime, Cellular-state heterogeneity, Weighted U-statistics, Wasserstein distance

## Abstract

Understanding genetic regulation across continuously evolving cellular states is fundamental to elucidating the molecular mechanisms underlying cellular differentiation. However, asynchronous cellular progression results in substantial heterogeneity in cellular-state composition across individuals, even in extensively sampled single-cell populations. Existing approaches for dynamic expression quantitative trait locus (eQTL) mapping often rely on pseudotime discretization, gene-specific expression trajectory reconstruction, or computationally intensive cell-level modeling, potentially compromising donor retention, temporal representation, or computational scalability. Here, we introduce SPINE (Similarity-based Pseudotime-Informed Nonparametric eQTL mapping), a distribution-aware statistical framework that integrates conventional and pseudotime-informed genetic association testing. Building upon a weighted U-statistic formulation, SPINE incorporates Wasserstein-based similarities between donor-specific empirical pseudotime distributions into rank-based genetic association testing, accommodating heterogeneous cellular-state coverage while preserving donors as independent units of inference. This formulation facilitates association discovery under diverse regulatory architectures without explicitly specifying the temporal functional form of genetic effects, while enabling computational scalability through reusable cellular-state similarities. Extensive simulations demonstrate favorable statistical calibration, competitive performance under static genetic regulation, and improved association recovery under complex dynamic regulatory architectures, particularly in the presence of uneven cellular sampling. Application to human heterogeneous differentiating cultures identified complementary genetic associations across cardiomyocyte and hepatocyte differentiation. Notably, SPINE-specific associations involving GSTO1 and SMDT1 identified distinct genotype-associated expression patterns across cardiomyocyte differentiation, while exploratory functional analyses highlighted mitochondrial calcium handling, a biologically relevant process in cardiac maturation. Together, these findings showcase SPINE as a scalable and flexible framework for investigating genetic regulation in heterogeneous and asynchronously evolving cellular populations. SPINE is implemented as an R package available at https://github.com/QuireMatics/SPINE.

## 1 Introduction

Genetic variation is a major determinant of interindividual differences in gene expression and represents an important molecular link between inherited sequence variation, cellular function, and susceptibility to complex human traits and diseases ^1;2^. Expression quantitative trait locus (eQTL) mapping has consequently emerged as a widely used approach for characterizing regulatory variation and interpreting genetic associations identified through genome-wide association studies (GWAS). Large-scale transcriptomic resources, including the Genotype-Tissue Expression (GTEx) project and the eQTLGen Consortium, have demonstrated that genetic regulation of gene expression is widespread across the human transcriptome and exhibits substantial tissue and cellular specificity ^2–4^. However, conventional eQTL studies have predominantly relied on expression measurements obtained from bulk tissues, which represent aggregated transcriptional signals from heterogeneous cellular populations and may obscure regulatory associations restricted to particular cellular contexts. Recent advances in population-scale single-cell RNA sequencing (scRNA-seq), together with individual-level genotyping, have enabled genetic regulatory effects to be investigated at finer cellular resolution, revealing associations that are not readily detectable using conventional bulk transcriptomic approaches ^5–7^.

Importantly, genetic regulation of gene expression is not necessarily a fixed characteristic of a tissue or an annotated cell type. Accumulating evidence indicates that the magnitude and, in some instances, the direction of genetic effects can vary continuously with cellular differentiation, maturation, activation, and responses to environmental perturbations ^8–12^. Such dynamic genetic regulation is particularly relevant to the interpretation of disease-associated genetic variants whose regulatory effects may manifest only within specific developmental or functional contexts. For example, Cuomo et al. ^8^ identified genetic regulatory effects that varied during endoderm differentiation, whereas Elorbany et al. ^10^ demonstrated that genetic effects during human cardiomyocyte differentiation can be lineage-specific and exhibit both linear and nonlinear patterns. Similarly, Kumasaka et al. ^11^ characterized nonlinear genetic regulatory dynamics during innate immune responses, highlighting the importance of transient transcriptional states in understanding interindividual variation in cellular responses. More recently, Valencia et al. ^12^ demonstrated that accounting for continuous variation in cellular perturbation states improved response eQTL discovery relative to conventional discrete-condition analyses. Collectively, these findings emphasize that a comprehensive characterization of genetic regulation requires consideration of the continuous biological processes through which cellular states emerge and evolve.

A fundamental challenge in investigating dynamic genetic regulation arises from interindividual heterogeneity in cellular progression. Cells originating from different individuals may progress through the same biological process at different rates, resulting in heterogeneous representation of developmental or functional states even when cells are collected under identical experimental conditions or at the same chronological time point ^8;10;13^. Advances in single-cell trajectory inference have enabled such processes to be reconstructed by ordering cells along continuous pseudotime trajectories, providing a representation of cellular progression that is not necessarily captured by chronological sampling time ^14;15^. Nevertheless, the availability of a common pseudotime coordinate does not ensure that individual donors contribute comparable numbers of cells or occupy comparable regions of the inferred trajectory. Consequently, donors may differ not only in their average pseudotime but also in the dispersion, shape, and relative representation of intermediate and terminal cellular states. These differences are particularly important when genetic regulatory effects are restricted to specific regions of a trajectory, because the observed transcriptional consequences of a genetic variant may depend on which cellular states are represented in the sample.

This challenge is particularly evident in recently developed heterogeneous differentiating culture (HDC) systems, in which human induced pluripotent stem cells asynchronously differentiate into diverse cellular populations. Popp et al. ^16^ generated HDCs from 53 human donors and profiled more than 900,000 cells using scRNA-seq, enabling the identification of eQTLs across 29 cell types and the characterization of genetic regulatory dynamics along multiple developmental trajectories. Despite the substantial cellular sampling depth of this study, the representation of individual donors across pseudotime was sufficiently heterogeneous to necessitate merging sparsely represented terminal pseudotime intervals, removing donor-specific pseudobulk samples containing fewer than five cells, and excluding donors represented in ten or fewer pseudotime intervals. Following these filtering procedures, the dynamic eQTL analyses included 35, 31, and 44 cell lines for the cardiomyocyte, hepatocyte, and neuronal differentiation trajectories, respectively. Furthermore, the authors employed a principal component analysis procedure accommodating missing observations because not all donors were adequately represented across the pseudotime intervals ^16^. These observations illustrate that increasing the total number of profiled cells does not necessarily guarantee uniform cellular coverage across individual donors or developmental trajectories.

To investigate dynamic genetic regulation, pseudotime-based approaches, such as sc-dynamic-eqtl, aggregate donor-specific expression within discrete pseudotime intervals to test genotype-by-pseudotime interactions ^10^. Although effective in identifying dynamic eQTLs, their application to irregularly sampled trajectories requires decisions regarding pseudotime discretization, minimum cellular coverage, merging of sparse intervals, and handling of missing donor-specific measurements, potentially affecting donor inclusion and temporal resolution. Alternative approaches, such as trajectory-inference-based dynamic single-cell Mendelian randomization (ti-scMR), use functional principal component analysis to reconstruct expression trajectories and derive time-integrated transcriptional summaries for genetic association analysis ^17^. While accommodating irregular longitudinal observations, these approaches rely on gene-specific functional representations rather than directly incorporating donor-specific distributions of cellular states. Cell-level methods, such as CellRegMap and GASPACHO, leverage mixed models and Gaussian processes, respectively, to characterize context-dependent and potentially nonlinear genetic effects ^18;11^. Despite their flexibility, repeated fitting of cell-level or gene-specific trajectory models can impose substantial computational demands when evaluating numerous genetic associations across multiple cellular lineages and experimental conditions.

Computational scalability represents an increasingly important consideration as population-scale single-cell studies continue to expand in cellular sampling depth and biological complexity. Unlike conventional eQTL studies conducted within a relatively limited number of tissues, contemporary single-cell experiments may require genetic association analyses across numerous cell types, developmental trajectories, perturbation conditions, and continuous cellular contexts. Previous applications of computationally intensive context-dependent eQTL methods have consequently restricted interaction analyses to previously identified genetic associations rather than exhaustively evaluating all eligible cis-regulatory variant-gene pairs ^18;7^. For example, in their HDC analysis, Popp et al. restricted computationally intensive topic-dependent interaction testing to 77,550 previously identified eQTLs ^16^. Although such screening strategies substantially reduce computational requirements, they may overlook regulatory associations whose marginal genetic effects are weak or undetectable. Nevertheless, there remains an opportunity to develop complementary donor-level association frameworks that incorporate continuous cellular heterogeneity without requiring reconstruction of gene-specific expression trajectories or repeated fitting of cell-level genotype-by-context models.

Motivated by these considerations, we propose SPINE (Similarity-based Pseudotime-Informed Nonparametric eQTL mapping), a distribution-aware statistical framework for genetic association discovery in heterogeneous and dynamically evolving cellular populations. Building upon weighted U-statistic approaches for genetic association analysis ^19;20^, SPINE represents the cellular-state composition of each individual through the empirical distribution of its cell-level pseudotime measurements. Pairwise similarities between individuals are subsequently constructed using the Wasserstein distance between their respective pseudotime distributions and incorporated into a rank-based genetic association statistic. By assigning greater relative weight to comparisons between individuals with similar cellular-state distributions, the proposed framework seeks to exploit biologically informative similarities in cellular composition while retaining the donor as the independent unit of statistical inference.

## 2 Methods

### 2.1 Overview and data representation

For a given gene, consider *n* independent donors with *m*_*i*_ cells from donor *i* in the trajectory or population of interest, let *y*_*ic*_ and *t*_*ic*_ denote the expression count and pseudotime of cell *c* = 1, …, *m*_*i*_. To preserve donors as independent observational units and avoid cellular pseudoreplication ^21–23^, expression is aggregated within donors as 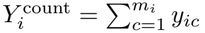 Following low-expression filtering, pseudobulk counts are normalized using the trimmed mean of M-values (TMM) method ^24^ and transformed to log-counts per million (log-CPM), denoted by *Y*_*i*_. To reduce sensitivity to extreme expression measurements, let *R*_*i*_ = rank(*Y*_*i*_) across donors, assigning average ranks to ties.

Let **G**_*i*_ = (*g*_*i*1_, …, *g*_*iK*_)^⊤^ denote the genotype vector, where *g*_*ik*_ ∈ {0, 1, 2} is the alternate-allele dosage of variant *k*. We focus on individual SNP-gene associations (*K* = 1), although variant sets (*K >* 1) are accommodated. Unlike expression, pseudotime is retained as the collection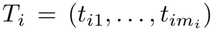, allowing cellular-state composition to be represented distributionally. SPINE combines these representations in a donor-level weighted U-statistic ^19;20^ without specifying a parametric likelihood for pseudobulk expression.

### 2.2 Pseudotime-informed genetic association

Building upon weighted U-statistic approaches for genetic association testing ^19;20^, SPINE distinguishes two complementary formulations: a non-heterogeneity-weighted U-statistic (NHU) that evaluates overall genetic association without incorporating cellular-state information, and a heterogeneity-weighted U-statistic (HWU) that incorporates similarities in cellular-state composition across donors.

Let *s*(**G**_*i*_, **G**_*j*_) and *h*(*R*_*i*_, *R*_*j*_) denote the genetic and covariate-adjusted expression similarity kernels, respectively, whose construction is described in Section 2.3. The unweighted association statistic is defined as

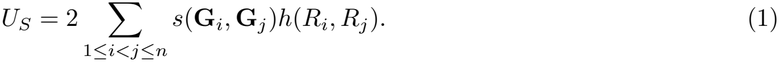

This statistic evaluates concordance between genetic and expression similarities across donor pairs without assigning different weights according to their cellular-state composition. Additional details of the unweighted formulation are provided in Supplementary Note 1 (Section 1.5).

To incorporate interindividual heterogeneity in cellular-state composition, we characterize each donor using the empirical distribution of its cell-level pseudotime measurements. Pseudotime values are globally rescaled across retained cells within the trajectory to [0, 1] using (*t*_*ic*_ − *t*_min_)/(*t*_max_ − *t*_min_). When all pseudotime values coincide, the normalized values are set to zero. Hereafter, *t*_*ic*_ denotes the normalized pseudotime.

The empirical cumulative distribution function (CDF) of donor *i* is defined as

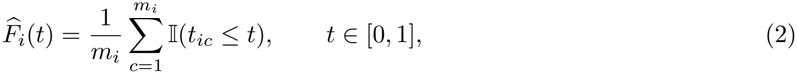

where I(·) denotes the indicator function. Unlike a single mean or median pseudotime, this representation retains information about the location, dispersion and shape of donor-specific cellular-state distributions, while accommodating unequal numbers of cells and irregular trajectory coverage.

Differences between donor-specific pseudotime distributions are quantified using the first Wasserstein distance ^25^,

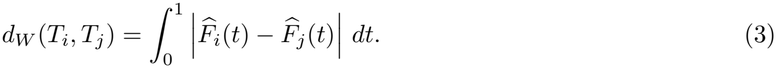

Following the heterogeneity-weighted U-statistic principle of Wei et al. ^20^, we incorporate cellular-state similarity as an additional component of the genetic association statistic. Specifically, the distance between donor-specific pseudotime distributions is transformed into a similarity weight,

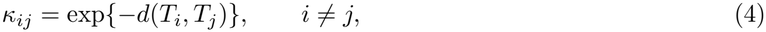

where *d* = *d*_*W*_ in the primary implementation. The Kolmogorov-Smirnov distance provides an alternative distributional distance (Supplementary Note 2, Section 1.6).

The exponential transformation assigns a weight of one to donors with identical empirical pseudotime distributions and progressively smaller weights to donors with increasingly dissimilar distributions. This construction is motivated by the possibility that differences in cellular-state composition may influence the genetic associations observed following donor-level expression aggregation. By assigning greater relative weight to comparisons between donors with similar cellular-state distributions, the proposed statistic incorporates this heterogeneity without requiring pseudotime-stratified expression measurements or specification of a particular functional form for genetic effects along the trajectory.

Incorporating these similarity weights into Equation (1) yields the proposed heterogeneity-weighted association statistic,

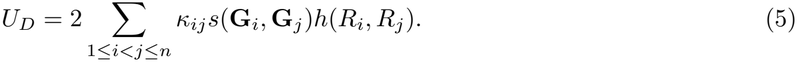

Both formulations employ the same genetic and expression similarity kernels. Their distinction lies in the relative contribution of individual donor pairs: whereas *U*_*S*_ does not incorporate cellular-state similarities, *U*_*D*_ assigns greater relative weight to comparisons between donors with similar pseudotime distributions. When all donors exhibit identical empirical pseudotime distributions, *κ*_*ij*_ = 1 for every donor pair and, consequently, *U*_*D*_ = *U*_*S*_. Thus, the unweighted statistic is a special case of the pseudotime-informed framework. Unlike approaches explicitly testing genotype-by-pseudotime interactions ^10;18^, the proposed statistic evaluates genetic association with donor-level expression while incorporating cellular-state similarity. Significant associations may arise from either constant or pseudotime-dependent genetic regulation and do not, by themselves, establish that genetic effects vary along pseudotime.

### 2.3 Genetic and expression similarity

Let **R** = (*R*_1_, …, *R*_*n*_)^⊤^ denote the donor-level expression rank vector and let **Z** be an *n* ×*q* full-column-rank design matrix containing an intercept and prespecified donor-level covariates, with *q < n*. To adjust for these covariates, define the residual projection matrix and residual rank variance as

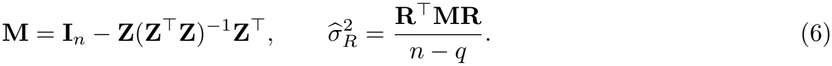

Provided that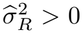, the standardized residual rank vector and pairwise expression similarity are defined

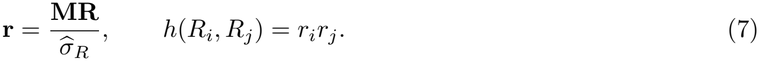

This symmetric cross-product kernel follows the rank-based weighted U-statistic framework ^19;20^. Positive values indicate residual ranks deviating in the same direction from their covariate-adjusted fitted values, whereas negative values indicate opposite deviations. With an intercept alone, the transformation reduces to centering and scaling the expression ranks.

For each variant *k*, let 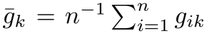denote the mean alternate-allele dosage across donors. Genetic similarity between donors *i* and *j* is defined using the centered genotype cross-product

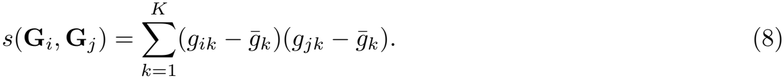

Unlike conventional standardized genomic relationship matrices ^26^, this kernel does not divide centered genotype dosages by their allele-frequency-dependent standard deviations. For individual SNP-gene association testing (*K* = 1), the kernel reduces to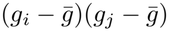.

Using these genetic and expression similarity kernels, the association statistics in Equations (1) and (5) can equivalently be expressed as

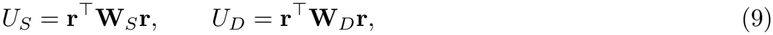

where **W**_*S*_ and **W**_*D*_ are symmetric *n* × *n* matrices with off-diagonal entries

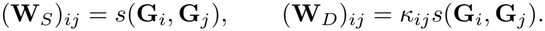

The diagonal entries of both matrices are set to zero to exclude within-donor self-comparisons. Let **K** denote the pseudotime similarity matrix with entries *κ*_*ij*_ and *κ*_*ii*_ = 1. The weighted genetic similarity matrix can consequently be represented as

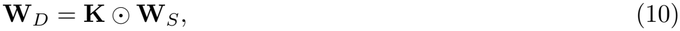

where ⊙ denotes the Hadamard product. These quadratic-form representations provide the basis for the common statistical inference procedure described in the following subsection.

### 2.4 Statistical inference

For *a* ∈ {*S, D*}, let **W**_*a*_ denote the corresponding symmetric, zero-diagonal genetic weight matrix. Both the weighted and unweighted association statistics have the quadratic-form representation *U*_*a*_ = **r**^⊤^**W**_*a*_**r**. Under the null hypothesis of no genetic association with donor-level expression conditional on the specified covariates, large positive values of *U*_*a*_ relative to its reference distribution provide evidence against the null. Following the asymptotic approximation for weighted U-statistics with cross-product rank kernels ^19;20^, we use the reference distribution

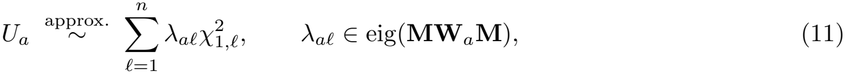

where 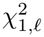 are independent chi-squared random variables with one degree of freedom and the eigenvalues are counted with multiplicity. Projection incorporates the covariate adjustment of the rank scores. The reference calculation treats the observed weight and projection matrices as fixed. Because the projected weight matrix need not be positive semidefinite, its eigenvalues may have either sign. The scaling of the eigenvalues corresponds to the statistic defined in Equation (5), without additional normalization by the number of donor pairs.

For an observed statistic *u*_*a*_, the upper-tail association *p* value is

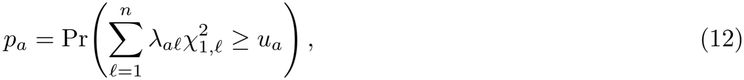

which can be evaluated numerically using Davies’ method ^27^. To account for multiple testing across SNP-gene pairs, association *p* values are adjusted using the Benjamini-Hochberg procedure ^28^.

This reference distribution follows the established weighted U-statistic approximation rather than an exact finite-sample distribution of the standardized expression ranks. Because rank scores and their residual variance are estimated from the data, and pseudotime similarities may themselves be derived from expression measurements, statistical calibration depends on the underlying null assumptions and cellular sampling configurations. We therefore assess the empirical calibration of the association *p* values through global-null simulation experiments under complete and uneven cellular sampling. Additional implementation details are provided in Supplementary Note 3 (Section 1.7).

### 2.5 Simulation design

We simulated population-level single-cell transcriptomic data using an adapted version of the ti-scMR simulation framework ^17^, which employs PROSSTT ^29^ to generate gene expression trajectories along pseudotime and incorporates donor-specific genetic effects following the splatPop framework ^30^. We considered four simulation scenarios: (i) null, with no genetic effects on gene expression; (ii) static eQTLs, with constant genetic effects across pseudotime; (iii) linear dynamic eQTLs; and (iv) nonlinear dynamic eQTLs. Each scenario was evaluated under two cell sampling strategies: complete sampling, in which cells were sampled approximately uniformly across the entire trajectory, and uneven sampling, in which cells were sampled from donor-specific Gaussian mixtures along pseudotime. We simulated 1,000 genes and 10,000 SNPs, varying the number of donors (25 or 50), cells per donor (250 or 500), and candidate SNPs per gene (20 or 50). Under these scenarios, we considered 20% genetically regulated genes, with 2 causal SNPs per regulated gene. Each simulation setting was repeated five times. We compared SPINE with two existing methods for single-cell static and dynamic eQTL mapping, sc-dynamic-eqtl ^10^ and ti-scMR ^17^, using type I error, statistical power, false discovery rate (FDR), Matthews correlation coefficient (MCC score) area under the receiver operating characteristic curve (AUROC score) as performance metrics. We additionally considered GASPACHO ^11^ and CellRegMap ^18^ for the comparative evaluation. However, neither method completed within 24 hours under our simulation settings. Due to their computational demands, these methods were excluded from subsequent performance comparisons. A summary of the simulation scenarios and parameter settings is provided in STable 1. Further details of the data-generating process, competing methods and performance metrics are provided in the Supplementary Materials (Section 1.1-1.3).

### 2.6 Real-data resources and preprocessing

We evaluated SPINE using the heterogeneous differentiating culture (HDC) dataset generated by Popp et al. ^16^, which provides a population-scale resource for investigating genetic regulation of gene expression during cellular differentiation. The dataset comprises scRNA-seq profiles from 53 human induced pluripotent stem cell (iPSC) lines derived from unrelated Yoruba individuals. The cells were differentiated under unguided culture conditions, generating heterogeneous populations spanning multiple cell types and developmental states. We obtained processed gene expression data and associated cellular metadata from the Gene Expression Omnibus (GEO; accession GSE266500). We utilized the expression data following the quality control procedures implemented by Popp et al. ^16^, which included the removal of doublets, cells with ambiguous donor assignments, cells with elevated mitochondrial read proportions, and cells with insufficient gene detection or excessively high transcript counts. Following quality control, the original dataset comprised 909,536 cells and 35,324 genes. Genotype data were independently obtained from the high-coverage 1000 Genomes Project reference panel ^31^ using the GRCh38 reference genome assembly. Matching genotype and expression data by donor identifiers yielded 52 of the 53 donors represented in the original study. We focused on the cardiomyocyte and hepatocyte differentiation trajectories to evaluate genetic associations in the presence of heterogeneous cellular-state coverage across donors. For each trajectory, we retained cells with available pseudotime measurements and matched donor-level genotypes. We adopted the pseudotime binning scheme of the original study, consisting of 15 intervals of equal pseudotime range, with the two intervals at each extreme combined to yield 13 effective intervals. Unlike the original analysis, which required donors to be represented in at least 11 intervals, we did not impose a minimum trajectory coverage requirement. This allowed us to retain donors with incomplete and uneven cellular-state coverage, consistent with the motivating setting for SPINE. Raw counts were aggregated within each donor and pseudotime interval, and genes with median pseudobulk counts greater than 10 and nonzero expression variance were retained. For SPINE, retained counts were further aggregated at the donor level, followed by TMM normalization. Candidate cis-eQTL pairs were constructed by considering variants located within 50 kb of each gene’s transcription start site. We restricted the analysis to biallelic variants with a minor allele frequency of at least 0.1 and complete genotype information across retained donors. Association testing was performed across all 22 autosomes. Results for the cardiomyocyte differentiation trajectory are presented in the main manuscript, while those for the hepatocyte differentiation trajectory are provided in the supplementary materials (Section 1.4).

### 2.7 Trajectory inference and characterization

The asynchronous differentiation of cells within HDCs provides a continuous representation of cellular progression across multiple developmental lineages. Popp et al. ^16^ identified cardiomyocyte, hepatocyte and neuronal differentiation trajectories using curated marker genes associated with successive stages of cellular differentiation. Trajectory-specific cell populations were identified using single-cell disease relevance scoring (scDRS), retaining cells with significant marker gene enrichment at a false discovery rate threshold of 0.1. Principal component analysis was subsequently performed on normalized and log-transformed gene expression profiles within each trajectory, with the first principal component serving as a measure of pseudotime. SPINE takes cell-level pseudotime measurements as input and does not require a particular trajectory inference algorithm. We therefore utilized the previously inferred pseudotime measurements for the cardiomyocyte and hepatocyte trajectories without performing additional trajectory inference. Within each trajectory, pseudotime measurements were rescaled to the interval [0, 1] across retained cells, preserving differences in cellular progression between donors. To characterize interindividual heterogeneity in cellular-state composition, each donor’s pseudotime distribution was represented by the empirical cumulative distribution function defined in Equation (2). Pairwise differences between donor-specific distributions were quantified using the first Wasserstein distance (Equation (3)). This representation captures differences in the location, dispersion and shape of the observed pseudotime distributions without requiring uniform cellular sampling across developmental states. Although pseudotime intervals were used during data preprocessing, SPINE utilizes the continuous cell-level pseudotime measurements to characterize donor-specific cellular-state distributions. The resulting donor-level distance matrix characterizes heterogeneity in developmental-state coverage and provides the basis for the similarity weights used in SPINE. This characterization connects the uneven cellular sampling scenarios considered in Section 2.5 to the cellular-state heterogeneity observed in real differentiating populations.

### 2.8 Population-level data eQTL mapping

We applied SPINE to identify cis-eQTL associations along the cardiomyocyte and hepatocyte differentiation trajectories using the candidate SNP-gene pairs defined in Section 2.6. Normalized donor-level pseudobulk expression profiles were converted into expression ranks following the procedure described in Section 2.1. Following Popp et al. ^16^, we included sex and the first 10 cell-line principal components (CLPCs) as donor-level covariates to account for broad interindividual differences in gene expression. CLPCs were estimated separately for each trajectory from donor-specific pseudobulk expression profiles across pseudotime intervals using nonlinear iterative partial least squares principal component analysis, which accommodates missing donor-interval combinations. Covariate adjustment was performed through the residual rank projection described in Section 2.3. Within each trajectory, pairwise Wasserstein distances between donor-specific pseudotime distributions were transformed into similarity weights using Equation (4). The resulting donor-level pseudotime similarity matrix was shared across candidate SNP-gene associations within the same trajectory. For each candidate association, genotype dosages and standardized covariate-adjusted expression ranks were combined with the pseudotime similarity weights to evaluate the weighted U-statistic *U*_*D*_ (Equation (5)). Statistical significance was assessed using the quadratic-form reference distribution described in Section 2.4, with upper-tail probabilities computed using Davies’ method. Multiple-testing correction was performed using the Benjamini-Hochberg procedure ^28^ across all tested cis SNP-gene pairs on the 22 autosomes, separately for each method and differentiation trajectory. Associations were declared significant at *<* 5%. Genes with at least one significant cis-eQTL association were classified as eGenes.

### 2.9 Functional enrichment analysis

To investigate the biological functions associated with genetic discoveries uniquely identified by SPINE, we performed Gene Ontology (GO) ^32^ biological process and Kyoto Encyclopedia of Genes and Genomes (KEGG) ^33^ pathway over-representation analyses using the R package clusterProfiler^34^. Gene identifiers were mapped using the human genome annotation package org.Hs.eg.db. Genes tested across the evaluated methods were used as the background gene set to account for differences in gene representation and eligibility for association testing. Enrichment *p*-values were adjusted separately for GO and KEGG using the Benjamini-Hochberg procedure ^28^.

## 3. Results

### 3.1 Heterogeneous cellular-state coverage across donors in differentiating cultures

To investigate interindividual heterogeneity in cellular progression, we examined the heterogeneous differentiating culture dataset generated by Popp et al. ^16^, comprising more than 900,000 cells derived from 53 human induced pluripotent stem cell lines undergoing asynchronous differentiation. We focused on the cardiomyocyte differentiation trajectory, comprising 83,870 cells across all 53 donors (Figure 1A). Despite substantial cellular sampling, the number of cells per donor ranged from 2 to 20,385 (median: 420), with pronounced differences in the representation of developmental states (Figure 1B). Donor-specific mean normalized pseudotime ranged from 0.153 to 0.698, while the interquartile range varied from 0.010 to 0.561. Together with the empirical cumulative distribution functions (SFigure 1), these observations reveal considerable heterogeneity in the location, dispersion, and shape of donor-specific cellular-state distributions. To examine the consequences of this heterogeneity for pseudotime-stratified genetic association analyses, we assessed cellular coverage across the 13 retained pseudotime intervals defined in the original HDC study (Figure 1C). Among the 689 possible donor-interval combinations, 103 (14.9%) contained no cells and 86 (12.5%) contained between one and four cells. Consequently, 27.4% of the donor-interval combinations failed to satisfy the minimum requirement of five cells for pseudobulk expression aggregation. Requiring adequate cellular coverage in more than ten intervals retained only 35 of the 53 donors (Figure 1D), consistent with the original dynamic eQTL analysis ^16^. Notably, incomplete trajectory coverage persisted even among donors contributing several thousand cells, with one such donor satisfying the minimum cellular coverage requirement in only five intervals (SFigure 2). These highlight a potential trade-off between temporal resolution and donor retention when expression is summarized across discrete pseudotime intervals.

**Figure 1:**
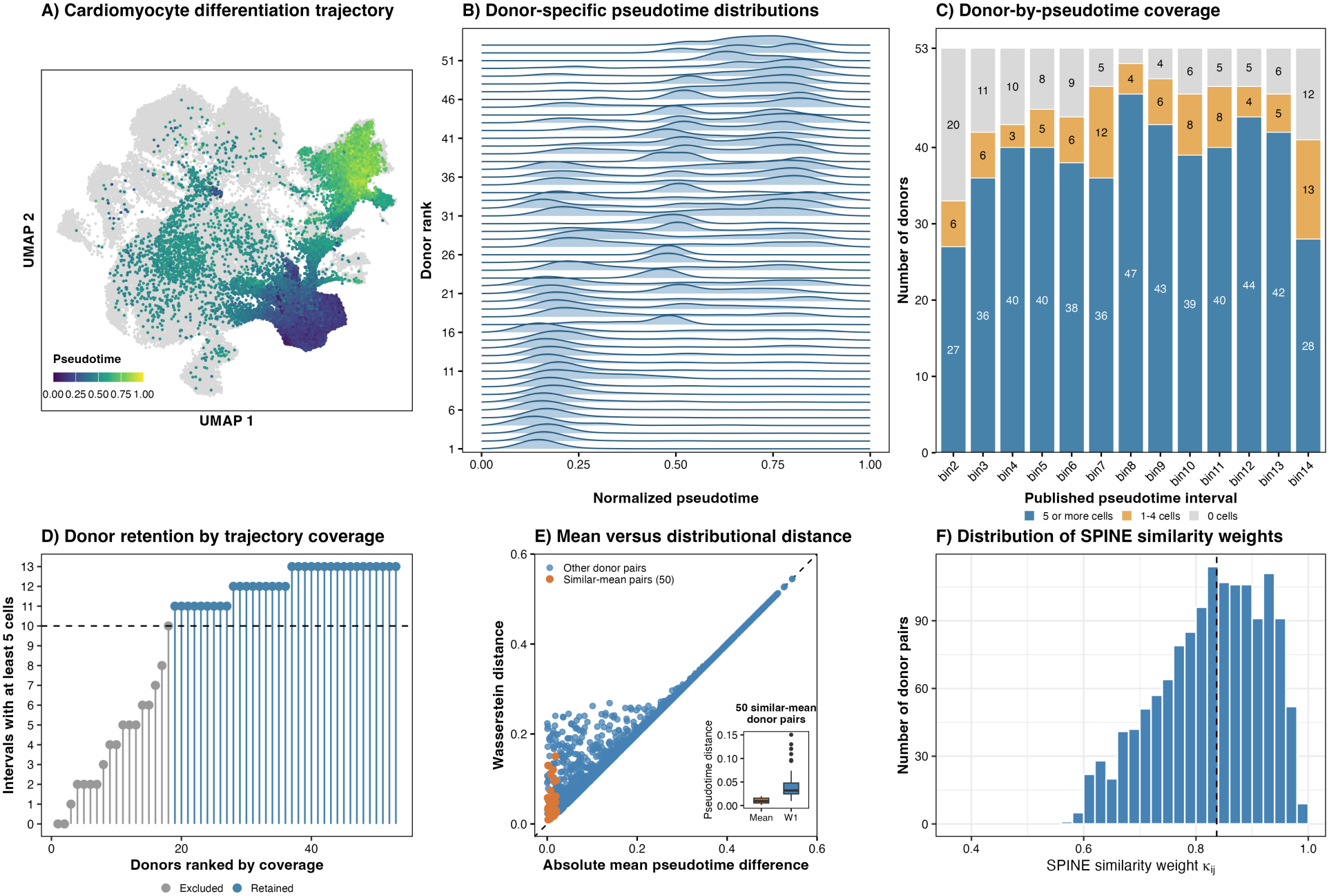
Interindividual heterogeneity in cellular-state composition motivates distribution-aware genetic association testing. **A)** Published UMAP embedding of the heterogeneous differentiating culture (HDC) dataset, highlighting 83,870 cells assigned to the cardiomyocyte differentiation trajectory across 53 donors. Cells are colored according to globally normalized pseudotime, with cells outside the trajectory shown in grey. **B)** Donor-specific pseudotime density distributions, with donors ranked by increasing mean pseudotime, illustrating interindividual variation in the location, dispersion and shape of cellular-state distributions. **C)** Donor representation across the 13 populated pseudotime intervals defined in the original HDC study. Stacked bars indicate the numbers of donors contributing no cells, 1-4 cells, or at least 5 cells to each interval. **D)** Number of pseudotime intervals containing at least 5 cells for each donor, ranked by increasing coverage. The dashed horizontal line denotes the published donor exclusion threshold, below or at which donors were excluded from the original dynamic eQTL analysis. **E)** Relationship between absolute differences in donor-specific mean pseudotime and first Wasserstein distances across 1,378 unique donor pairs. The dashed diagonal denotes equality between the two distance measures. The inset compares both measures for 50 donor pairs with similar mean pseudotime (absolute difference ≤ 0.02), restricting the comparison to donors contributing at least 100 cells each. **F)** Distribution of pairwise pseudotime similarity weights, *κ*_*ij*_ = exp(− *d*_*ij*_), used in the SPINE framework, where *d*_*ij*_ denotes the Wasserstein distance between the empirical pseudotime distributions of donors *i* and *j*. The dashed vertical line indicates the median similarity weight.

To assess whether the observed distributional heterogeneity was primarily attributable to poorly sampled donors, we progressively increased the minimum cellular sampling requirement from 1 to 50, 100, 250, and 500 cells, retaining 53, 47, 40, 35, and 25 donors, respectively (SFigure 3). The median pairwise Wasserstein distance decreased from approximately 0.178 across all donors to 0.145 among donors contributing at least 500 cells, retaining approximately 81% of its original magnitude. Thus, considerable interindividual heterogeneity remained evident even among extensively sampled donors, indicating that the observed distributional differences were not restricted to individuals with limited cellular sampling. We next investigated whether average pseudotime adequately captured differences in cellular-state composition by comparing absolute differences in mean pseudotime with Wasserstein distances across all 1,378 unique donor pairs (Figure 1E). Although the two measures were comparable for many donor pairs occupying distinct regions of the trajectory, considerable distributional differences were observed even among donors with similar mean pseudotime. This discrepancy was particularly evident among 50 donor pairs with comparable mean pseudotime, highlighting differences in cellular-state composition that were obscured by a single measure of central tendency. Transforming the Wasserstein distances into the similarity weights employed by SPINE yielded considerable variation across donor pairs, with a median similarity of approximately 0.84 (Figure 1F), providing a continuous representation of interindividual cellular-state similarity for genetic association testing. Collectively, these findings demonstrate that substantial cellular sampling does not necessarily ensure comparable developmental coverage across donors, that discretization-based coverage requirements can considerably reduce donor retention, and that average pseudotime alone may inadequately characterize differences in cellular-state composition. These observations motivate a distribution-aware framework that incorporates continuous cellular-state similarities into donor-level genetic association testing without requiring uniform trajectory coverage or gene-specific expression trajectory reconstruction.

### 3.2 SPINE incorporates cellular-state distributions into donor-level genetic association testing

The substantial interindividual heterogeneity in cellular-state composition observed in the HDC data highlights an important challenge for investigating genetic regulation along continuous biological trajectories. When genetic effects vary with cellular progression, the regulatory signal captured by donor-level expression measurements may depend on the relative representation of cellular states within each donor. Consequently, donors exhibiting comparable average developmental progression may nevertheless capture different aspects of the underlying genetic regulatory process. Motivated by these observations, we developed SPINE (Similarity-based Pseudotime-Informed Nonparametric eQTL mapping), a distribution-aware framework that incorporates interindividual similarities in cellular-state composition into donor-level genetic association testing (Figure 2). SPINE separates the representation of gene expression from that of cellular-state composition. Gene expression is aggregated into donor-level pseudobulk measurements and represented using covariate-adjusted expression ranks, thereby retaining the donor as the independent unit of statistical inference. In contrast, cellular-state composition is characterized using the empirical distribution of cell-level pseudotime measurements for each donor. This representation retains information about the location, dispersion, and shape of donor-specific cellular-state distributions without requiring donors to contribute equal numbers of cells or to be represented across predefined pseudotime intervals.

**Figure 2:**
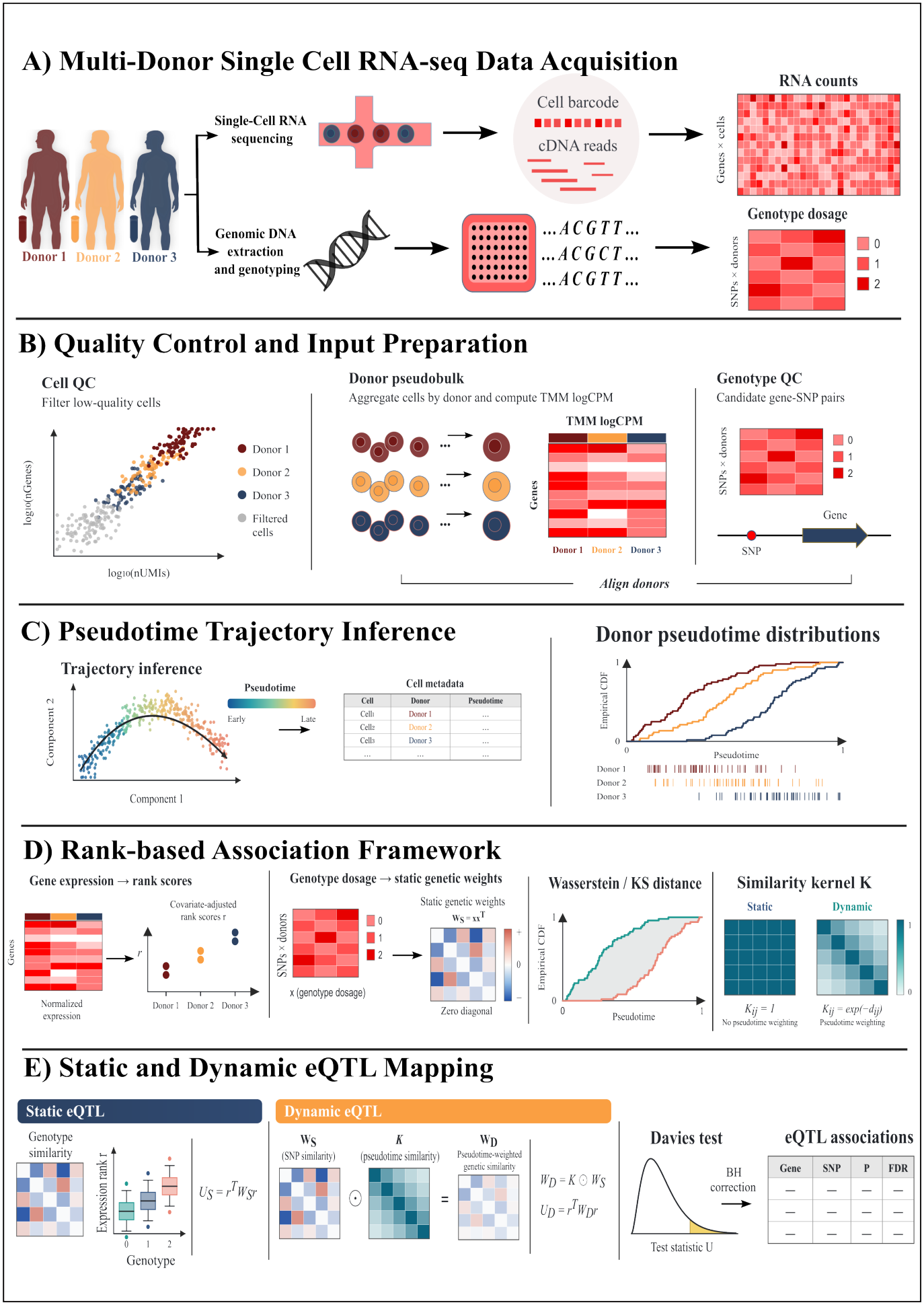
Overview of the SPINE framework for static and pseudotime-informed eQTL mapping. **A)** Single-cell transcriptomic and genomic profiling of multiple donors generates gene-by-cell expression count matrices and SNP-by-donor genotype dosage matrices. **B)** Following quality control, single-cell expression counts are aggregated at the donor level and normalized, while genotype data are filtered to identify candidate SNP-gene pairs. **C)** Trajectory inference assigns pseudotime values to individual cells, enabling the characterization of donor-specific cellular-state distributions through empirical cumulative distribution functions. **D)** SPINE transforms normalized gene expression into rank scores and constructs genetic similarity weights from genotype dosages. Pairwise distances between donor-specific pseudotime distributions are used to construct a similarity kernel, with uniform weights for static analysis and distance-dependent weights for dynamic analysis. **E)** Static and dynamic eQTL associations are evaluated within a unified rank-based testing framework using unweighted and pseudotime-weighted genetic similarity matrices, respectively. Statistical significance is assessed using Davies’ method, followed by Benjamini-Hochberg correction for multiple testing to identify significant SNP-gene associations.

Building upon established weighted U-statistic approaches for genetic association analysis ^19;20^, SPINE incorporates cellular-state information by weighting pairwise genetic and expression similarities according to the similarity of the corresponding donor-specific pseudotime distributions. Distributional differences are quantified using the first Wasserstein distance ^25^ and transformed into similarity weights, such that donor pairs exhibiting comparable cellular-state compositions receive greater relative weight than those exhibiting more divergent compositions. The resulting heterogeneity-weighted association statistic is given by *U*_*D*_ = 2 ∑_1≤*i<j*≤*n*_ *κ*_*ij*_*s*(**G**_*i*_, **G**_*j*_)*h*(*R*_*i*_, *R*_*j*_), where *s*(**G**_*i*_, **G**_*j*_) and *h*(*R*_*i*_, *R*_*j*_) denote the genetic and covariate-adjusted expression similarities, respectively, and *κ*_*ij*_ denotes the similarity between the empirical pseudotime distributions of donors *i* and *j*. The corresponding unweighted association statistic, obtained by setting *κ*_*ij*_ = 1 for all donor pairs, evaluates genetic associations without incorporating cellular-state information (Supplementary Note 1, Section 1.5). The two formulations therefore provide a unified statistical framework for investigating the contribution of cellular-state information to genetic association discovery. A distinguishing feature of SPINE is that cellular-state information is incorporated through a donor-level similarity matrix that can be constructed once for a given trajectory and donor set and subsequently reused across candidate SNP-gene associations. Consequently, the framework does not require repeated reconstruction of gene-specific expression trajectories, pseudotime discretization for expression aggregation, or fitting of cell-level genotype-by-context interaction models. Furthermore, association testing does not require preliminary significance in an unweighted eQTL analysis, allowing eligible genetic associations to be evaluated directly using the pseudotime-informed formulation. Together, these features provide a complementary strategy for investigating genetic regulation in populations characterized by irregular and heterogeneous cellular-state coverage. Rather than explicitly estimating genetic effect trajectories or testing genotype-by-pseudotime interactions, SPINE seeks to improve genetic association discovery by incorporating similarities in the cellular contexts represented by individual donors. Significant associations may therefore reflect either constitutive or dynamic genetic regulation. We subsequently investigated whether incorporating this distributional information maintains appropriate statistical calibration and improves genetic association discovery under dynamic regulatory architectures, while facilitating computationally scalable eQTL mapping.

### 3.3 Statistical null calibration under heterogeneous cellular sampling

We first evaluated the statistical operating characteristics of SPINE and competing methods using data generated using the ti-scMR adapted simulation framework ^17^. Simulations encompassed static, linear dynamic, and nonlinear dynamic regulatory architectures under complete and uneven cellular-state sampling, with varying numbers of donors, cells per donor, and candidate SNPs per gene. All competing methods were evaluated using the same simulated datasets and underlying causal associations. Empirical type I error was evaluated under null simulations at a nominal significance level of 0.05, whereas association discoveries were determined following Benjamini-Hochberg correction at an FDR threshold of 0.05 ^28^. Calibration results for dynamic settings with 20 candidate SNPs per gene are presented in Figure 3, while those with 50 candidate SNPs per gene are presented in SFigure 4. Under nonlinear dynamic simulation settings, SPINE maintained empirical type I error close to the nominal significance level, ranging from 4.81% to 5.54% under complete sampling and from 4.74% to 5.4% under uneven sampling. Under linear dynamic settings, SPINE exhibited similar behavior. In comparison, ti-scMR exhibited greater variability in empirical type I error under uneven sampling, with deviations from the theoretical null distribution in the upper tail of the QQ plots. Results for sc-dynamic-eqtl were available under complete sampling but could not be obtained under uneven sampling because it requires binning cells along pseudotime, and no pseudotime bin contained sufficient cells from all donors to perform the analysis. Statistical calibration under static regulatory architectures is presented in SFigure 5 and SFigure 6. These results highlight the favorable false-positive control of SPINE under dynamic regulatory architectures and provide a basis for interpreting subsequent differences in association recovery across regulatory architectures and cellular sampling designs.

**Figure 3:**
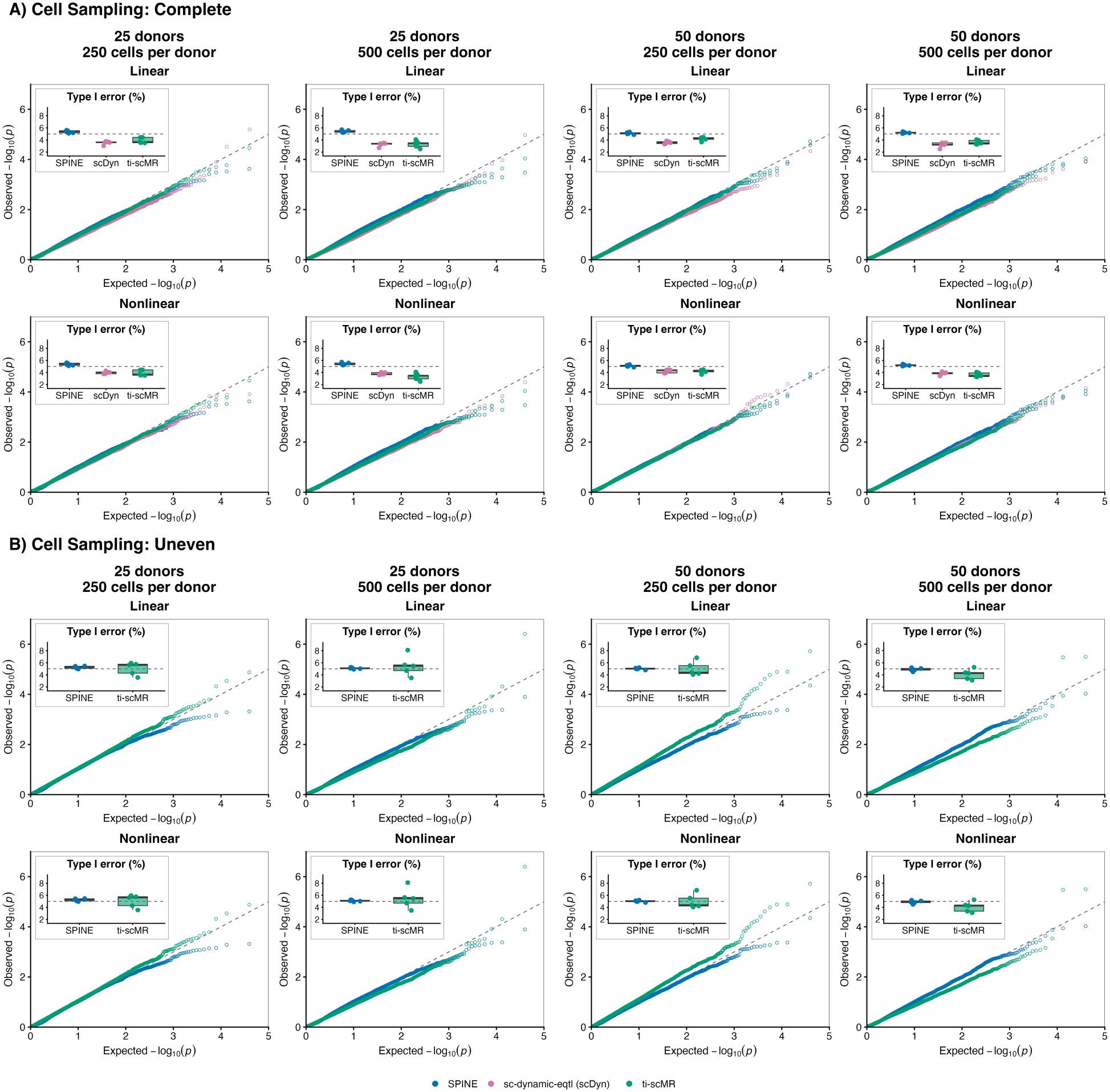
Statistical null calibration of dynamic eQTL methods under complete and uneven cellular sampling. Quantile-quantile (QQ) plots comparing the distributions of observed raw *p*-values for SPINE, sc-dynamic-eqtl (scDyn), and ti-scMR under null simulations with no causal eQTL associations. Results are presented for linear and nonlinear dynamic settings under **A)** complete and **B)** uneven cellular sampling, with varying numbers of donors (25 and 50) and cells per donor (250 and 500), and 20 candidate SNPs per gene. QQ plots are generated using the first simulation replicate, with the dashed diagonal indicating the expected distribution under a well-calibrated null model. Inset boxplots summarize empirical type I error rates across five independent simulation replicates, with individual points representing replicate-specific estimates and the horizontal dashed line indicating the nominal significance level of 5%. Results for sc-dynamic-eqtl could not be obtained under uneven sampling because the method requires binning cells along pseudotime, and no pseudotime bin contained sufficient cells from all donors to perform the analysis.

### 3.4 Genetic association recovery under complete cellular-state sampling

We next investigated the ability of SPINE to recover genetic associations arising from different regulatory architectures under complete and uneven cellular-state sampling. We first considered the complete sampling setting, in which cells from each donor were sampled across the developmental trajectory. As a reference, we examined association recovery under static genetic regulation, considering the existing sc-dynamic-eqtl and trajectory-informed framework of ti-scMR, which provide analytical procedures for investigating both static and dynamic genetic regulation ^17;10^. SPINE demonstrated substantial static association recovery under complete sampling, with median statistical power reaching 74%, compared with 77.25% and 11.75% for ti-scMR and sc-dynamic-eqtl, respectively (STable 2 and STable 3). Importantly, SPINE maintained median FDR below the nominal threshold of 0.05 across all evaluated static configurations under complete sampling. Having established the applicability of SPINE to conventional static genetic association testing, we next investigated its performance under increasingly complex dynamic regulatory architectures. Performance metrics for dynamic association testing were summarized using the median across five simulation replicates. Under linear dynamic regulation, where genetic effect magnitudes progressively increased along pseudotime, the statistical power of SPINE increased with both donor sample size and cellular sampling depth (Figure 4 and SFigure 7). Under complete sampling, SPINE consistently achieved greater statistical power than sc-dynamic-eqtl across all evaluated configurations. Although ti-scMR achieved greater statistical power in most configurations involving 25 donors, SPINE consistently outperformed ti-scMR in configurations involving 50 donors, with improvements ranging from 10.5 to 18 percentage points. For example, with 50 donors, 500 cells per donor, and 20 candidate SNPs per gene, SPINE achieved a power of 64.75%, compared with 54.25% and 38.75% for ti-scMR and sc-dynamic-eqtl, respectively.

**Figure 4:**
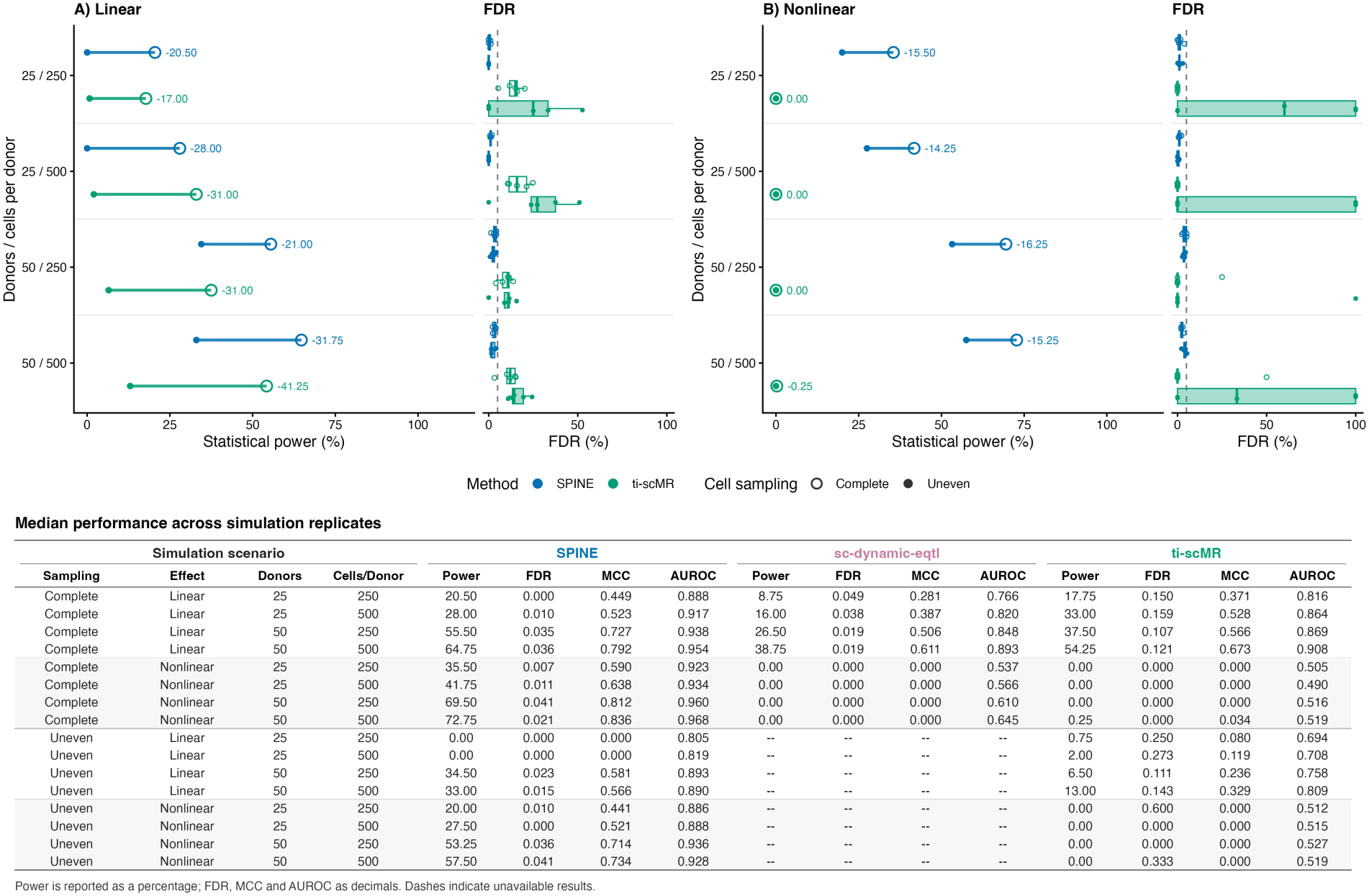
Impact of uneven cellular-state sampling on dynamic eQTL discovery. Performance of SPINE, sc-dynamic-eqtl and ti-scMR under simulated dynamic regulatory architectures with 20 candidate SNPs per gene and two causal SNPs per causal gene. **A)** Linear and **B)** nonlinear dynamic regulation. Dumbbell plots compare median statistical power across five simulation replicates under complete (open circles) and uneven (filled circles) cellular-state sampling for different combinations of donor sample size and cellular sampling depth. Numerical annotations indicate the difference in median power between uneven and complete sampling, expressed in percentage points, with negative values indicating a reduction in power. Adjacent boxplots show the distribution of false discovery proportions across five simulation replicates, with unfilled and filled boxes representing complete and uneven sampling, respectively. Individual points represent simulation replicates, and dashed vertical lines indicate the nominal false discovery rate (FDR) threshold of 5%. The accompanying table summarizes median statistical power, FDR, Matthews correlation coefficient score (MCC) and area under the receiver operating characteristic curve (AUROC) across simulation replicates. Power is expressed as a percentage, whereas the remaining metrics are reported as decimals. Dashes indicate unavailable sc-dynamic-eqtl results under uneven sampling because the method requires binning cells along pseudotime, and no pseudotime bin contained sufficient cells from all donors to perform the analysis.

The differences in association recovery were particularly pronounced under nonlinear dynamic regulation (Figure 4 and SFigure 7). In contrast to the progressively increasing genetic effects considered in the linear dynamic simulations, the nonlinear architecture introduced oscillatory changes in genetic effect magnitude along pseudotime following the absolute-sine function employed in the original ti-scMR simulation framework ^17^. Under complete sampling, SPINE achieved statistical power ranging from 24.25% to 72.75%, whereas ti-scMR and sc-dynamic-eqtl exhibited negligible association recovery under their evaluated implementations, with median power not exceeding 0.25%. Across configurations involving 50 donors, SPINE achieved statistical power exceeding 60%. For example, with 50 donors and 500 cells per donor, SPINE achieved power of 72.75% and 67.25% when 20 and 50 candidate SNPs per gene were considered, respectively. These findings illustrate the potential flexibility of the similarity-based formulation of SPINE in recovering genetic associations arising under complex regulatory architectures without requiring explicit specification of the temporal form of genetic effects. Collectively, these results demonstrate that under complete cellular-state sampling, SPINE retains the ability to recover static genetic associations while exhibiting its principal statistical advantages under dynamic regulatory architectures, particularly nonlinear regulation and linear regulation in sufficiently large donor cohorts.

### 3.5 SPINE preserves genetic association recovery under uneven cellular-state sampling

We next investigated the performance of SPINE and competing methods under uneven cellular-state sampling, where the representation of cellular states along the developmental trajectory varied substantially across donors. Under static genetic regulation, SPINE achieved statistical power comparable to ti-scMR across configurations involving 50 donors, with power ranging from 53.75% to 61.5% for SPINE and from 52.75% to 61.75% for ti-scMR, whereas sc-dynamic-eqtl exhibited zero median statistical power across all evaluated configurations. Notably, SPINE maintained median FDR below the nominal threshold of 0.05 across all static configurations under uneven cellular-state sampling (STable 2 and STable 3). For dynamic association testing, results for sc-dynamic-eqtl could not be obtained under uneven sampling in our evaluated implementation because its required pseudotime binning procedure did not yield intervals with sufficient cellular representation across all donors. Under linear dynamic regulation, the differences in association recovery between SPINE and ti-scMR became more pronounced under uneven cellular-state sampling (Figure 4 and SFigure 7).Across configurations involving 50 donors, SPINE achieved statistical power ranging from 27.75% to 34.5%, compared with 4.75% to 13% for ti-scMR, corresponding to improvements of 17.25 to 28 percentage points. Association recovery remained challenging for both approaches in smaller donor cohorts. Under nonlinear dynamic regulation, SPINE retained appreciable association recovery, with statistical power ranging from 10% to 57.5%, while ti-scMR exhibited zero median power across all evaluated configurations. Across configurations involving 50 donors, SPINE achieved statistical power ranging from 48.75% to 57.5%. For example, with 50 donors and 500 cells per donor, SPINE achieved power of 57.5% and 52.5% when 20 and 50 candidate SNPs per gene were considered, respectively. Increasing the number of candidate SNPs per gene from 20 to 50 generally reduced statistical power, consistent with the additional challenges associated with detecting a fixed number of causal variants among a larger set of candidate associations. Nevertheless, the relative advantage of SPINE in configurations involving 50 donors persisted across both sampling strategies.

Comparison of the results under complete and uneven cellular-state sampling revealed differences in the extent to which statistical power was compromised across association-testing frameworks and dynamic regulatory architectures, as illustrated by the differences in median statistical power between the two sampling strategies (Figure 4 and SFigure 7). Under linear dynamic regulation, SPINE exhibited smaller reductions in median statistical power than ti-scMR across all configurations involving 50 donors. The reduction in power ranged from 19.25 to 32.5 percentage points for SPINE, compared with 27.5 to 41.25 percentage points for ti-scMR. Across these four configurations, the average reduction in statistical power was 26.13 percentage points for SPINE, compared with 34.63 percentage points for ti-scMR. Relative to their respective mean powers under complete sampling, SPINE retained approximately 54.5% of its statistical power, whereas ti-scMR retained approximately 20.1%. These findings indicate that the increased relative advantage of SPINE under uneven sampling was associated with greater preservation of genetic association recovery in the presence of heterogeneous cellular-state representation. Under nonlinear dynamic regulation, the reduction in statistical power for SPINE ranged from 14.25 to 16.75 percentage points across the evaluated configurations, with an average reduction of approximately 15.19 percentage points in configurations involving 50 donors. These observations demonstrate that substantial nonlinear association recovery was retained despite heterogeneous developmental coverage across donors. Importantly, the greater association recovery achieved by SPINE was accompanied by favorable false discovery control. Under uneven cellular-state sampling, SPINE maintained median FDR below the nominal threshold of 0.05 across all evaluated linear and nonlinear dynamic configurations, whereas ti-scMR exceeded this threshold across all linear dynamic configurations. Under nonlinear dynamic regulation, ti-scMR exhibited zero median statistical power, accompanied by substantial false discovery proportions in several configurations.

The extent to which statistical power was preserved under uneven cellular-state sampling was nevertheless dependent on donor sample size. Under linear dynamic regulation, SPINE exhibited zero median power in configurations involving 25 donors, even when cellular sampling depth was increased from 250 to 500 cells per donor. In contrast, configurations involving 50 donors exhibited substantially greater association recovery under uneven sampling. Increasing cellular sampling depth within these larger donor cohorts did not consistently improve association recovery under uneven linear dynamic regulation. These observations are particularly relevant in the context of our empirical characterization of the HDC dataset, where requiring sufficient cellular representation across predefined pseudotime intervals resulted in substantial donor exclusion. These findings highlight the importance of retaining sufficiently informative donor cohorts while accommodating heterogeneous cellular-state representation, rather than relying solely on increased cellular sampling depth or imposing uniform trajectory coverage. Collectively, these results illustrate that uneven cellular-state sampling can substantially compromise genetic association recovery, although its impact differs across association-testing frameworks, regulatory architectures, and donor sample sizes. The greater preservation of statistical power exhibited by SPINE under linear dynamic regulation in sufficiently large donor cohorts, together with its sustained recovery of associations under nonlinear regulatory architectures and favorable false discovery control, highlights the potential utility of distribution-aware association testing for investigating genetic regulation in heterogeneous and asynchronously differentiating cellular populations.

### 3.6 Pseudotime-informed genetic association mapping in heterogeneous differentiating cultures

We applied SPINE to the HDC dataset to investigate genetic associations in the presence of heterogeneous cellular-state coverage across donors. We focused on the cardiomyocyte differentiation trajectory characterized by Popp et al. ^16^, using the original trajectory assignments and inferred pseudotime measurements (Figure 5A, B). Following genotype matching, the analysis comprised 82,464 cells from 52 donors, including individuals with restricted or uneven developmental coverage. Rather than requiring adequate cellular representation across discrete pseudotime intervals, SPINE incorporates similarities between donor-specific empirical pseudotime distributions directly into genetic association testing. This formulation accommodates interindividual differences in cellular-state composition while retaining donors irrespective of the completeness of their developmental coverage.

**Figure 5:**
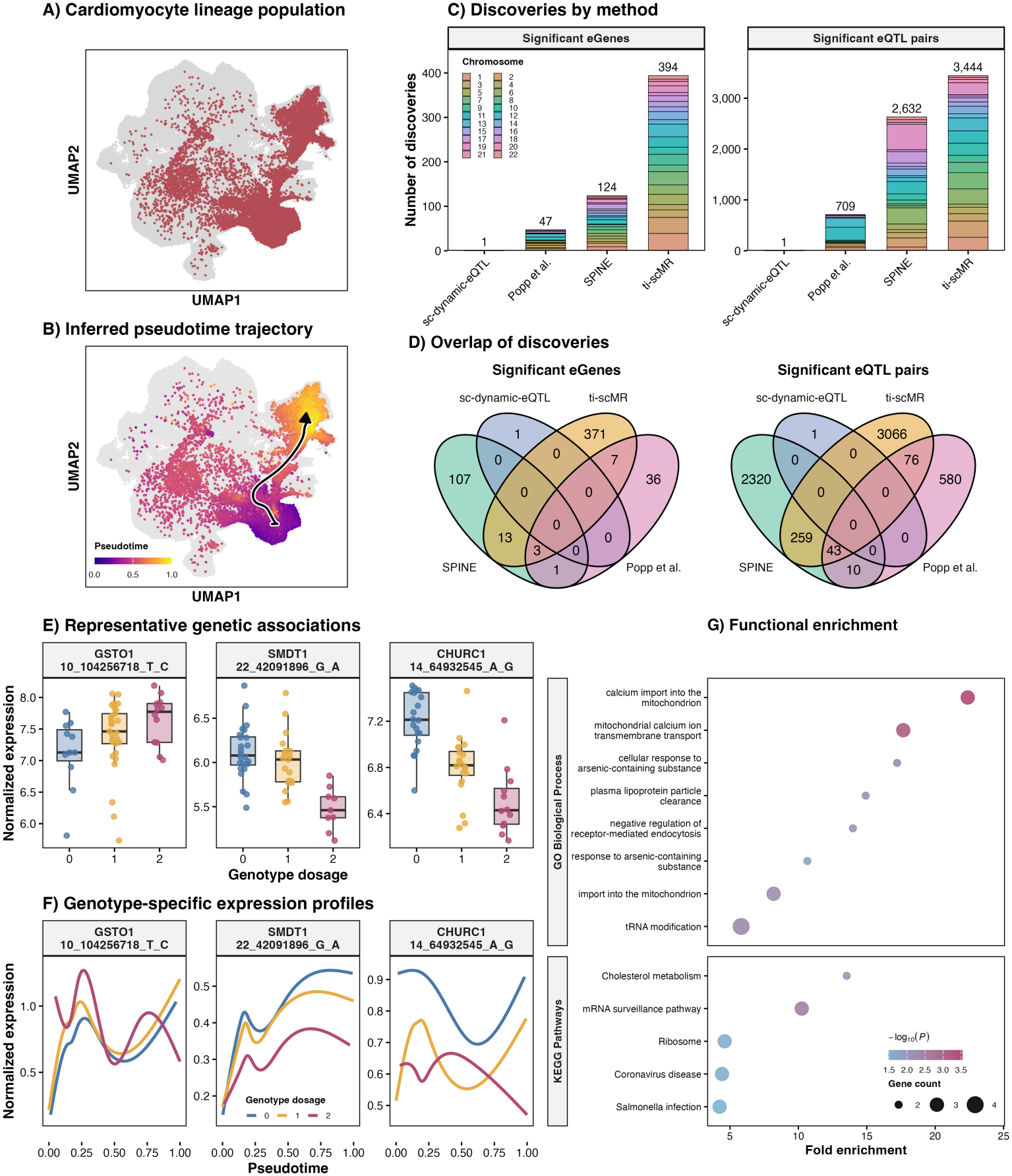
Pseudotime-informed genetic association mapping along the cardiomyocyte differentiation trajectory. **A)** UMAP visualization of the heterogeneous differentiating culture (HDC) dataset, highlighting cells assigned to the cardiomyocyte differentiation trajectory in red, with the remaining cells shown in gray. **B)** Visualization of the original inferred cardiomyocyte differentiation trajectory, with cells colored according to normalized pseudotime and the arrow indicating the direction of developmental progression. **C)** Chromosome-wise distribution of significant eGenes and cis SNP-gene associations identified by SPINE, sc-dynamic-eQTL and ti-scMR, alongside the published dynamic eQTL discoveries of Popp et al. ^16^. **D)** Overlap of significant eGenes and SNP-gene associations across methods. **E)** Donor-level normalized expression stratified by genotype dosage for three representative SNP-gene associations uniquely identified by SPINE. Individual points represent donors, central lines indicate medians, boxes represent the interquartile range and whiskers extend to the most extreme observations within 1.5 times the interquartile range. **F)** Continuous genotype-specific expression profiles for the corresponding SNP-gene associations across normalized pseudotime. **G)** Gene Ontology biological process and KEGG pathway over-representation analyses of eGenes uniquely identified by SPINE. Dot size represents the number of contributing genes, color indicates the negative logarithm of the nominal *P*-value and the horizontal axis represents fold enrichment.

We evaluated SPINE, sc-dynamic-eQTL and ti-scMR using a common panel of 2,319,025 candidate cis SNP-gene pairs across the 22 autosomes, incorporating covariate adjustment where supported by the respective methods. At a genome-wide SNP-gene pair-level adjusted *p*-value threshold of 5%, SPINE identified 2,632 significant associations involving 124 eGenes, compared with one association involving one eGene for sc-dynamic-eQTL and 3,444 associations involving 394 eGenes for ti-scMR (Figure 5C). For comparison, the original analysis by Popp et al. ^16^ reported 709 dynamic eQTL associations involving 47 eGenes using a donor cohort selected based on pseudotime coverage. The limited number of discoveries obtained using sc-dynamic-eQTL is consistent with its relatively low statistical power observed in our simulation analyses. Moreover, its reliance on pseudotime binning makes association testing sensitive to incomplete cellular-state coverage across donors, as demonstrated by the inability to obtain results under uneven sampling in our simulations. Given the substantial heterogeneity in cellular-state representation within the HDC dataset, these coverage limitations may have contributed to the limited association recovery observed using sc-dynamic-eQTL. In contrast, SPINE incorporates donor-specific cellular-state distributions into association testing without requiring expression aggregation within discrete pseudotime intervals, allowing the retention of donors with heterogeneous developmental coverage. A chromosome-wise summary of the number of significant eGenes and SNP-gene associations identified by each method is provided in STable 4. Although ti-scMR identified the largest number of associations, its elevated FDR in the simulation analyses warrant caution when interpreting the higher discovery rate in the real data. Comparison of the discovery sets revealed considerable differences in the genetic associations identified by the respective methods (Figure 5D). Among the associations detected by SPINE, 2,320 SNP-gene pairs and 107 eGenes were not identified as significant by either competing method or reported in the original dynamic eQTL analysis. SPINE also recovered 53 exact SNP-gene associations reported by Popp et al., providing concordance with previously reported genetic effects while identifying additional candidate regulatory associations. These findings illustrate that incorporating continuous donor-level cellular-state similarities provides a complementary representation of genetic association in heterogeneous differentiating populations, particularly when donors exhibit irregular developmental coverage.

To characterize the expression patterns underlying SNP-gene associations uniquely identified by SPINE, we examined three representative genes with established roles in calcium regulation, mitochondrial function, and embryonic development: *GSTO1, SMDT1*, and *CHURC1. GSTO1* has been implicated in the regulation of cardiac ryanodine receptor activity and intracellular calcium release ^35^, while *SMDT1* encodes an essential regulatory component of the mitochondrial calcium uniporter involved in mitochondrial calcium uptake and cardiac energetics ^36^. *CHURC1* encodes Churchill, a developmental regulator implicated in fibroblast growth factor-mediated cell fate specification during early embryogenesis ^37^. Donor-level normalized expression increased with genotype dosage for *GSTO1*, whereas *SMDT1* and *CHURC1* exhibited decreasing expression with increasing dosage (Figure 5E). Continuous genotype-specific expression profiles further revealed variation in the magnitude and shape of expression trajectories across pseudotime (Figure 5F). In particular, *GSTO1* exhibited nonlinear expression patterns with changes in the relative ordering of genotype-specific profiles during differentiation. *SMDT1* showed increasing expression over much of developmental progression, with sustained genotype-dependent separation at later pseudotime, whereas *CHURC1* exhibited non-parallel expression trajectories across genotype groups. These patterns illustrate the diversity of genotype-associated expression profiles identified by SPINE without requiring gene-specific trajectory reconstruction as part of the association testing procedure.

To investigate the biological functions represented among the 107 eGenes uniquely identified by SPINE, we performed exploratory Gene Ontology and KEGG pathway over-representation analyses using the genes eligible for association testing as the background. Mitochondrial calcium handling emerged as a prominent biological theme among the nominally enriched processes (Figure 5G). In particular, calcium import into the mitochondrion (22.4-fold enrichment, nominal *P* = 2.89 × 10^−4^) and mitochondrial calcium ion transmembrane transport (17.7-fold enrichment, nominal *P* = 5.99 × 10^−4^) were both represented by *SMDT1, UCP2*, and *SPG7*. Mitochondrial calcium handling is closely associated with cardiac energetics, calcium homeostasis, and the functional maturation of stem cell-derived cardiomyocytes ^38;36;39^. *SMDT1* encodes *EMRE*, an essential component of the mitochondrial calcium uniporter whose assembly is regulated in part through *SPG7*-mediated protein turnover ^40^. *UCP2* regulates mitochondrial energy metabolism and has been implicated in the metabolic transition accompanying human pluripotent stem cell differentiation ^41^. The identification of these functionally related genes provides biological context for the associations uniquely identified by SPINE, particularly the representative *SMDT1* association. Although no GO biological processes or KEGG pathways remained significant following multiple-testing correction, the nominal enrichment results highlight mitochondrial calcium handling as a biologically relevant process for further investigation.

We further applied SPINE to the hepatocyte differentiation trajectory to examine its applicability beyond cardiomyocyte development. At a genome-wide pair-level FDR of 5%, SPINE identified 3,867 associations involving 203 eGenes, compared with six associations involving four eGenes for sc-dynamic-eQTL and 14,376 associations involving 1,606 eGenes for ti-scMR (SFigure 8 and STable 5). Collectively, these analyses demonstrate the applicability of SPINE to distinct developmental trajectories characterized by heterogeneous cellular-state coverage. By representing developmental progression through donor-specific pseudotime distributions rather than requiring uniform representation across discrete pseudotime intervals, SPINE provides a complementary strategy for investigating genetic associations in population-scale single-cell studies of asynchronous differentiation.

## 4 Discussion

Characterizing genetic regulation across continuously evolving cellular states is essential for understanding the molecular mechanisms underlying cellular differentiation and phenotypic variation. However, the asynchronous nature of many biological processes introduces additional challenges for genetic association testing arising from heterogeneous cellular-state representation across individuals and potentially complex regulatory architectures. Here, we introduced SPINE, a distribution-aware genetic association framework that incorporates similarities between donor-specific cellular-state distributions directly into donor-level association testing. Our findings highlight the practical relevance of accounting for cellular-state heterogeneity, the flexibility of similarity-based association testing under diverse dynamic regulatory architectures, and the importance of considering donor sample size and cellular-state coverage jointly when investigating genetic regulation along developmental trajectories.

Our empirical characterization of the HDC dataset ^16^ revealed substantial differences in the location, dispersion, and coverage of donor-specific pseudotime distributions despite extensive cellular sampling along the cardiomyocyte differentiation trajectory. These differences persisted among extensively sampled individuals, indicating that increasing cellular sampling depth alone does not necessarily ensure comparable representation of developmental states. Furthermore, approximately 27% of donor-pseudotime interval combinations did not satisfy the minimum cellular coverage requirement employed in the original dynamic eQTL analysis, while applying the corresponding donor eligibility criteria excluded approximately one-third of the donor cohort. These observations reveal an important practical trade-off between temporal representation and donor retention in pseudotime-stratified analyses. Importantly, donors with comparable mean pseudotime also exhibited appreciable differences in their empirical pseudotime distributions, demonstrating that a single measure of developmental progression may obscure informative differences in cellular-state composition. Together, these findings provide a direct empirical justification for the Wasserstein-based representation employed by SPINE, which incorporates information from complete cellular-state distributions into genetic association testing without requiring uniform representation across predefined developmental intervals.

The simulation analyses highlighted the dependence of genetic association recovery on the underlying regulatory architecture. Under complete cellular-state sampling, SPINE consistently achieved greater statistical power than sc-dynamic-eqtl for linear dynamic regulation and outperformed ti-scMR across configurations involving 50 donors, with more pronounced advantages under nonlinear dynamic regulation. Differences in the statistical formulations of these methods provide potential explanations for these observations. The nonlinear formulation of sc-dynamic-eqtl relies on genotype-by-pseudotime interactions involving a second-order polynomial basis ^10^, which, although effective in characterizing quadratic regulatory patterns, may inadequately approximate the more complex oscillatory genetic effects considered in our simulations. Similarly, the time-cumulative formulation of ti-scMR reconstructs individual-specific expression trajectories using functional principal component analysis and summarizes their temporal variation through integration ^17^. While this provides a flexible representation of longitudinal expression, the extent to which temporally localized genetic signals are preserved depends on how these signals contribute to the resulting cumulative expression summaries. In contrast, SPINE evaluates concordance between donor-level genetic and expression similarities without explicitly specifying the temporal functional form of genetic effects or requiring pseudotime-stratified expression measurements. Although the individual contributions of these methodological differences were not isolated in our simulations, the observed association recovery illustrates the potential flexibility of similarity-based testing when the underlying regulatory architecture is complex or incompletely understood. Furthermore, separating cellular-state representation from individual genetic association tests enables SPINE to reuse donor-level cellular-state similarities across gene-variant associations, reducing redundant computations and providing a practical formulation for large-scale association testing.

A particularly important finding was the differential impact of uneven cellular-state sampling on genetic association recovery. Under linear dynamic regulation, configurations involving 50 donors exhibited an average reduction in median statistical power of approximately 26.1 percentage points for SPINE, compared with 34.6 percentage points for ti-scMR. Relative to their respective mean powers under complete sampling, SPINE retained approximately 54.5% of its statistical power, whereas ti-scMR retained approximately 20.1%. SPINE also retained substantial association recovery under nonlinear dynamic regulation, achieving statistical power ranging from 48.75% to 57.5% across uneven-sampling configurations involving 50 donors. In contrast, the inability to obtain dynamic association testing results for sc-dynamic-eqtl under uneven sampling in our evaluated implementation illustrates the practical challenges that may arise when interval-specific expression measurements require sufficient cellular representation across donors. This observation is consistent with the incomplete trajectory coverage and consequent donor exclusion observed in the HDC dataset. Importantly, increasing cellular sampling depth from 250 to 500 cells per donor did not rescue linear dynamic association recovery in configurations involving 25 donors, where SPINE exhibited zero median statistical power, whereas increasing the donor sample size substantially improved statistical power. These findings emphasize that cellular sampling depth, cellular-state representation, and donor sample size contribute distinct sources of information to genetic association studies. While increased cellular sampling can improve the characterization of donor-specific expression and cellular-state distributions, it does not increase the number of independently sampled genotypes. Consequently, analytical strategies requiring uniform trajectory coverage at the expense of substantial donor exclusion may compromise genetic association recovery. Although SPINE cannot fully compensate for information lost through incomplete cellular-state sampling, its relative preservation of statistical power in sufficiently large donor cohorts, together with favorable false discovery control under uneven sampling, highlights its potential utility for investigating genetic regulation in heterogeneous developmental systems.

The population-level analysis of the HDC dataset illustrated the utility of SPINE for genetic association mapping in cellular populations with heterogeneous developmental coverage across donors. By avoiding pseudotime interval-based donor eligibility requirements, SPINE enabled genetic association mapping despite substantial interindividual differences in cellular-state representation. Notably, sc-dynamic-eQTL identified only one and four eGenes along the cardiomyocyte and hepatocyte differentiation trajectories, respectively, consistent with its relatively low statistical power under complete sampling and the inability to obtain results under uneven sampling in our simulation analyses. Although the limited association recovery in the HDC dataset cannot be attributed solely to pseudotime binning, these observations highlight the potential limitations of interval-based approaches in cellular populations characterized by heterogeneous developmental coverage. The associations identified uniquely by SPINE, together with those overlapping previously reported discoveries, illustrate its potential to complement existing approaches by providing an alternative representation of cellular-state heterogeneity in genetic association testing. Representative associations involving *GSTO1, SMDT1*, and *CHURC1* exhibited diverse genotype-specific expression patterns across pseudotime, consistent with the complexity of regulatory architectures that may arise during cellular differentiation. The identification of functionally related genes, including *SMDT1, UCP2*, and *SPG7*, further suggested a potential connection between SPINE-specific discoveries and mitochondrial calcium handling, a process relevant to cardiac energetics and cellular maturation ^40;41;38;36^. Although these biological processes were only nominally enriched, they provide biological context for the observed associations. Moreover, the application of SPINE to the hepatocyte differentiation trajectory, where representative associations and nominally enriched processes were related to metabolic regulation and intracellular membrane trafficking, illustrated its applicability beyond cardiomyocyte development. While differences in discovery counts across methods cannot establish relative accuracy in the absence of known causal associations, these analyses demonstrate the feasibility of incorporating heterogeneous cellular-state distributions into population-scale genetic association mapping without restricting the analysis to individuals with extensive developmental coverage.

The findings of this study also highlight several considerations regarding the application and interpretation of SPINE. Firstly, the comparative performance across regulatory architectures demonstrates the complementary strengths of SPINE and conventional eQTL mapping approaches. While approaches such as ti-scMR exhibited greater statistical power under static regulation with complete sampling, SPINE showed comparable performance. These findings support the particular utility of SPINE in settings involving heterogeneous cellular-state distributions and potentially complex dynamic regulation while preserving its applicability to static association testing. Secondly, SPINE exhibited limited statistical power in configurations involving smaller donor cohorts and lower cellular sampling depths, particularly under dynamic regulatory architectures. However, statistical power generally improved with increasing donor sample size and cellular sampling depth, illustrating the ability of SPINE to effectively leverage complementary sources of variation for genetic association discovery. Differences in statistical calibration further emphasize the importance of considering statistical power and false-positive control jointly, particularly in smaller donor cohorts. Thirdly, as with other trajectory-informed approaches, SPINE depends on the reliability of inferred pseudotime; however, its formulation is independent of the trajectory inference method, allowing flexibility in selecting biologically appropriate and validated developmental trajectories. Fourthly, donor-specific cellular-state distributions may also reflect both biological and technical sources of variation, highlighting the importance of appropriate quality control, covariate adjustment, and sensitivity analyses, as illustrated by our assessment of cellular sampling heterogeneity in the HDC dataset. Finally, SPINE primarily facilitates pseudotime-informed genetic association discovery rather than explicitly testing or estimating temporal variation in genetic effects. Subsequent genotype-by-pseudotime interaction testing and characterization of genotype-specific expression trajectories can therefore provide complementary insights into the timing and nature of identified regulatory effects. Together, these considerations define the scope and complementary role of SPINE in investigating genetic regulation across heterogeneous and continuously evolving cellular populations.

In conclusion, SPINE provides a complementary framework for investigating genetic regulation in heterogeneous and continuously evolving cellular populations by integrating donor-specific cellular-state distributions into genetic association testing. Our findings emphasize the importance of considering cellular-state representation, regulatory architecture, and donor sample size jointly when investigating dynamic genetic regulation, providing a distribution-aware perspective for association discovery in population-scale single-cell transcriptomic studies.

## Availability of Data and Materials

The single-cell RNA sequencing data, including processed gene expression measurements, cell-level metadata, and inferred pseudotime measurements from the heterogeneous differentiating culture dataset, are publicly available from the GEO database under accession number GSE266500. Genotype data were obtained from the high-coverage expanded 1000 Genomes Project (GRCh38), available in GDS format at https://gds-stat.s3.amazonaws.com/download/1000g/index.html. The published eQTL summary statistics from Popp et al. are available through Zenodo at https://zenodo.org/records/13694387. The source code for SPINE, simulation studies, comparative analyses and real-data applications is available on GitHub at https://github.com/QuireMatics/SPINE. The source code is licensed under an MIT License.

## Acknowledgments

This research was supported by faculty start-up funds from School of Public Health-Bloomington, Indiana University.

