## Supplementary Materials for "SPINE: A scalable distribution-aware eQTL mapping statistical framework for heterogeneous cellular differentiation systems"

- **2 Supplementary Figures** — **10**
- **3 Supplementary Tables** — **18**

### 1 Supplementary Text

#### 1.1 Simulation framework

##### 1.1.1 Simulation of donor-level genotypes

We simulated genotypes for 10,000 SNPs following the simulation framework of Sun et al.[1]. For each SNP $j$, the effect allele frequency $\pi_j$ was independently sampled as $\pi_j \sim \text{Uniform}(0.05, 0.95)$. The genotype dosage of SNP $j$ for donor $i$ was then generated as $Z_{ij} \sim \text{Binomial}(2, \pi_j)$, where $Z_{ij} \in \{0, 1, 2\}$ denotes the number of effect alleles carried by donor $i$. Genotypes were simulated independently across SNPs and donors, without explicitly modeling linkage disequilibrium. SNPs with a minor allele frequency below 0.1 or zero genotype variance were excluded from subsequent analyses.

##### 1.1.2 Simulation of single-cell expression trajectories

We used PROSSTT[2] to simulate the expression of 1,000 genes along a developmental trajectory consisting of two sequential segments with a total of 20 discrete pseudotime points. Baseline gene expression trajectories were generated as weighted combinations of eight latent expression programs. Following the simulation framework of Sun et al.[1], which incorporates genetic effects based on splatPop[3], donor-specific genetic effects were introduced into the baseline expression trajectories as

$$\mu_g(t) = \phi_g \sum_{k=1}^{K} w_k(t) h_{kg},$$

where $K = 8$ denotes the number of expression programs, $w_k(t)$ represents the activity of expression program $k$ at pseudotime $t$, $h_{kg}$ denotes its contribution to gene $g$, and $\phi_g$ is a gene-specific expression scaling factor. Donor-specific genetic effects were incorporated into the baseline expression trajectories as

$$\mu_{ig}(t) = \mu_g(t) \left[ 1 + \sum_{j \in \mathcal{C}_g} Z_{ij} \delta_{jg}(t) \right],$$

where $\mathcal{C}_g$ is the set of causal SNPs regulating gene $g$, $Z_{ij}$ is the genotype dosage of SNP $j$ for donor $i$, and $\delta_{jg}(t)$ denotes the genetic effect of SNP $j$ on gene $g$ at pseudotime $t$. For genes without genetic regulation, $\mathcal{C}_g = \varnothing$, such that $\mu_{ig}(t) = \mu_g(t)$. For cell $c$ from donor $i$, expression counts were generated from a negative binomial distribution parameterized by its mean and variance, $Y_{icg} \sim \text{NegBin}(\nu_{icg}, \sigma^2_{icg})$, where $\nu_{icg} = s_{ic} \mu_{ig}(t_{ic}), \sigma^2_{icg} = \alpha_g \nu^2_{icg} + \beta_g \nu_{icg}$. Here, $s_{ic}$ denotes a cell-specific sequencing depth scaling factor, and $t_{ic}$ denotes the pseudotime of the cell. Gene-specific dispersion parameters were independently generated as $\log(\alpha_g) \sim \mathcal{N}\left(\log(0.2), [\log(1.5)]^2\right)$, and $\log(\beta_g - 1) \sim \mathcal{N}\left(0, [\log(1.5)]^2\right)$. Single-cell expression counts were generated using the negative binomial sampling procedure implemented in PROSSTT[2].

##### 1.1.3 Simulation of genetic effects

We considered four simulation scenarios representing different forms of genetic regulation along pseudotime.

1. **Null:** No genetic effects were introduced for any SNP-gene pair,

   $$\delta_{jg}(t) = 0.$$

2. **Static eQTL:** Genetic effects remained constant across pseudotime,

   $$\delta_{jg}(t) = \theta_{jg}.$$

3. **Linear dynamic eQTL:** Genetic effects increased linearly along pseudotime,

   $$\delta_{jg}(t) = \theta_{jg} \frac{t}{T_{\max} - 1},$$

   where $T_{\max} = 20$ denotes the total number of discrete pseudotime points.

4. **Nonlinear dynamic eQTL:** Genetic effects varied nonlinearly along pseudotime,

$$\delta_{jg}(t) = \sqrt{2}\theta_{jg}|\sin(t)|.$$

For each causal SNP-gene pair, the underlying genetic effect coefficient was independently sampled from a gamma distribution, $\theta_{jg} \sim \text{Gamma}\left(3.6, \text{scale} = \frac{1}{12}\right)$. Under the null scenario, none of the 1,000 genes were genetically regulated. Under the alternative scenarios, 20% genes were randomly selected to be genetically regulated, with 2 causal SNPs randomly assigned to each regulated gene. For each gene, a candidate set of either 20 or 50 SNPs was constructed by including all causal SNPs, where applicable, and randomly sampling additional noncausal SNPs without replacement. All remaining candidate SNP-gene pairs were assigned zero direct genetic effects and were treated as noncausal associations in the performance evaluation.

##### 1.1.4 Cell sampling strategies

To investigate the impact of heterogeneous cell distributions along pseudotime, we considered two cell sampling strategies.

1. **Complete sampling:** Cells from each donor were sampled approximately uniformly across the entire developmental trajectory, ensuring that every discrete pseudotime point was represented.

2. **Uneven sampling:** Cells from each donor were sampled along pseudotime using a donor-specific mixture of three Gaussian distributions, $f_i(t) = \frac{1}{3}\sum_{k=1}^{3} \mathcal{N}(t; m_{ik}, \sigma_{ik}^2)$, where the component means $m_{ik}$ were randomly selected from the discrete pseudotime points without replacement, and the component-specific standard deviations were independently sampled as $\sigma_{ik} \sim \text{Uniform}(0.5, 2)$. The mixture distributions were generated independently for each donor, resulting in heterogeneous cell distributions and potentially incomplete coverage of the developmental trajectory.

The total number of cells per donor was held constant within each simulation setting under both sampling strategies. This allowed us to assess the effect of differences in pseudotime coverage independently of variation in the total number of cells sampled per donor. To avoid introducing uncertainty associated with trajectory inference, the true simulated pseudotime values were used in all subsequent analyses requiring pseudotime.

#### 1.2 Comparison with existing methods

To evaluate the performance of SPINE, we compared it with existing approaches for mapping static and dynamic eQTLs. These methods employ different statistical strategies, including linear regression, functional principal component analysis and genotype-by-pseudotime interaction testing.

**ti-scMR (Time-cumulative eQTL):** The time-cumulative eQTL approach (cum_eqtl) implemented within the ti-scMR framework[1] uses FPCA through the PACE algorithm to reconstruct donor-specific gene expression trajectories from sparse and irregularly sampled single-cell observations. The reconstructed expression trajectories are integrated over pseudotime relative to the population-level mean trajectory to obtain donor-specific cumulative expression offsets. Genetic associations with these cumulative expression measurements are subsequently evaluated using conventional eQTL regression. We included this approach in the evaluation of static eQTL mapping.

**sc-dynamic-eqtl (Static):**
For static eQTL mapping, sc-dynamic-eqtl[4] performs context-specific genetic association analyses using pseudobulk expression profiles. Within each cellular context, genetic associations are evaluated using Gaussian linear regression models incorporating genotype dosage and expression-derived principal components as covariates. The resulting effect size estimates and their standard errors are jointly analyzed using multivariate adaptive shrinkage, implemented in the mashr R package, to characterize the sharing of genetic effects across cellular contexts. Static eQTLs are identified as associations exhibiting significant genetic effects across all considered contexts.

**sc-dynamic-eqtl (Dynamic):** sc-dynamic-eqtl[4] is a statistical framework for identifying genetic effects on gene expression that vary along cellular differentiation trajectories. Cells are partitioned into pseudotime bins, and expression measurements are aggregated within each donor and bin to generate pseudobulk expression profiles. The method uses Gaussian linear regression models incorporating genotype, pseudotime, and their interaction, while adjusting for donor-level principal components and their interactions with pseudotime. Linear and nonlinear dynamic effects can be investigated using linear and quadratic pseudotime interaction terms, respectively. The regression models are fitted using the `lmFit()` function from the limma R package.

**ti-scMR (Interactive dynamic eQTL):** The interactive dynamic eQTL approach (int_eqtl) implemented within the ti-scMR framework[1] identifies genetic effects that vary along pseudotime. The trajectory is partitioned into discrete intervals, and expression measurements are averaged within each donor and interval to generate aggregated expression profiles. The method incorporates genotype dosage, interval-specific pseudotime and their interaction into a regression model. Dynamic eQTLs are identified by testing the significance of the genotype-by-pseudotime interaction term using MatrixEQTL[5].

#### 1.3 Evaluation Metrics

For evaluating performance of SPINE and all the other methods in mapping static and dynamic eQTLs we performed comprehensive comparison using key metrics like type I error, false discovery rate (FDR), statistical power and Matthews correlation coefficient (MCC score) area under the receiver operating characteristic curve (AUROC score).

**Type 1 Error:** The probability of incorrectly rejecting a true null hypothesis. It represents the risk of falsely identifying significant difference when there is none.

$$\text{Type 1 Error} = \frac{\text{FP}}{\text{FP + TN}}$$

**FDR:** FDR represents the expected proportion of false positives among all significant findings.

$$\text{FDR} = \frac{\text{FP}}{\text{FP + TP}}$$

**Statistical Power:** It represents the likelihood that the hypothesis test will correctly reject the null hypothesis.

**Mathews Correlation Coefficient (MCC score):** It evaluates the quality of binary and multi-class classifications by providing a single value that summarizes the information in confusion matrix. It ranges from -1 to 1: a score of 1 indicates perfect predictions, 0 indicates completely random predictions, and -1 indicates predictions that are completely opposite of the actual outcomes. MCC evaluates models based on true positives, true negatives, false positives, and false negatives, helping to minimize significant errors in findings.

$$\text{MCC} = \frac{\text{(TP * TN) - (FP * FN)}}{\sqrt{\text{(TP + FP)(TP + FN)(TN + FP)(TN + FN)}}}$$

**Area under Receiver Operating Characteristic (AUROC) score:** The Receiver Operating Characteristic (ROC) curve illustrates the performance of binary and multiclass classification models at different threshold values. It is a plot of the true positive rate against the false positive rate for all possible threshold values. The AUROC curve indicates the model's performance, with scores ranging from 0 to 1. Higher AUROC values, closer to 1, signify better model performance.

#### 1.4 Pseudotime-informed genetic association mapping along the hepatocyte differentiation trajectory

To examine the applicability of SPINE to a developmental trajectory distinct from cardiomyocyte differentiation, we extended our analysis to the hepatocyte lineage characterized by Popp et al.[6] (SFigure 8A, B). As in the cardiomyocyte analysis, we retained the original trajectory assignments and inferred pseudotime measurements and performed genetic association testing without additional donor exclusion based on cellular-state coverage. We evaluated SPINE, sc-dynamic-eQTL, and ti-scMR using a common panel of 2,652,319 candidate cis variant-gene associations across the 22 autosomes. At a genome-wide pair-level adjusted $p$-value threshold of 5%, SPINE identified 3,867 significant associations involving 203 eGenes, whereas sc-dynamic-eQTL identified six associations involving four eGenes and ti-scMR identified 14,376 associations involving 1,606 eGenes (SFigure 8C and STable 5). The limited number of discoveries obtained using sc-dynamic-eQTL is consistent with its relatively low statistical power observed in our simulation analyses. Furthermore, its reliance on pseudotime binning makes association testing sensitive to incomplete cellular-state coverage across donors, as demonstrated by the inability to obtain results under uneven sampling in our simulations. Given the pronounced heterogeneity in cellular-state representation within the heterogeneous differentiating culture (HDC) dataset, such coverage limitations may have contributed to the limited association recovery observed using sc-dynamic-eQTL. In contrast, SPINE does not require expression aggregation within discrete pseudotime intervals, allowing genetic association testing while accommodating differences in developmental coverage across donors. Although ti-scMR identified a greater number of associations, these differences in discovery counts should be interpreted in the context of the distinct statistical objectives of the methods and the elevated false discovery rates observed for ti-scMR under the evaluated simulation settings. The original HDC study reported 472 dynamic eQTLs involving 44 eGenes using a more restrictive donor eligibility criterion[6]. Comparison with these published discoveries revealed 64 shared variant-gene associations involving an overlap of five eGenes. Across all evaluated methods and the published results, SPINE identified 154 eGenes and 3,585 variant-gene associations not detected by the other methods at their respective significance thresholds (SFigure 8D).

To further characterize the expression patterns underlying SPINE-specific discoveries, we examined representative associations involving *NAPRT*, *PDCD6IP*, and *ATG12*, genes implicated in $NAD^+$ biosynthesis, intracellular membrane trafficking, and autophagy, respectively[7–9]. Donor-level normalized expression of *NAPRT* decreased with increasing genotype dosage, whereas *PDCD6IP* exhibited a positive association with genotype dosage. For *ATG12*, donors carrying one or two alternative alleles generally exhibited higher expression than those carrying no alternative alleles (SFigure 8E). Continuous genotype-specific expression profiles revealed distinct patterns of expression variation along pseudotime (SFigure 8F). For *NAPRT*, genotype-specific profiles exhibited sustained separation alongside nonlinear changes in expression during differentiation. In contrast, *PDCD6IP* exhibited a pronounced decline in expression during early developmental progression, followed by relatively gradual changes at later pseudotime. The expression profiles of *ATG12* displayed more complex nonlinear patterns, including changes in the relative ordering of genotype groups. These examples illustrate the diversity of expression patterns underlying the associations identified by SPINE without requiring explicit specification of a linear or nonlinear temporal form of genetic effects.

Exploratory functional enrichment analysis of eGenes uniquely identified by SPINE highlighted biological processes related to methionine metabolism, sulfur amino acid biosynthesis and ESCRT-mediated membrane remodeling (SFigure 8G). In particular,methionine biosynthesis (16.5-fold enrichment, nominal $P = 6.17 \times 10^{-3}$), methionine metabolism (15-fold enrichment, nominal $P = 7.49 \times 10^{-3}$), and S-adenosylmethionine metabolism (15-fold enrichment, nominal $P = 7.49 \times 10^{-3}$) were represented by *APIP* and *MRI1*. These processes are of particular biological interest given the central role of the liver in methionine and S-adenosylmethionine metabolism[10]. Additionally, viral budding via the host ESCRT complex (12.4-fold enrichment, nominal $P = 1.71 \times 10^{-3}$) was represented by *PDCD6IP*, *MVB12A*, and *CHMP4A*, reflecting shared cellular machinery involved in endosomal sorting and membrane remodeling[8]. This observation provides biological context for the representative *PDCD6IP* association identified by SPINE. Among KEGG pathways, the ribosome pathway exhibited the strongest evidence of enrichment (4.3-fold enrichment, nominal $P = 4.47 \times 10^{-4}$, adjusted $P = 0.082$), involving eight SPINE-specific eGenes. Although no GO biological processes or KEGG pathways reached statistical significance following multiple-testing correction at an FDR of 5%, the nominally enriched terms provide biological context for the genetic associations identified by SPINE and highlight functionally relevant processes for further investigation.

Together with the cardiomyocyte results, the hepatocyte analysis illustrates the applicability of SPINE to developmental trajectories. The recovery of genetic associations across both lineages supports the practical utility of incorporating donor-specific cellular-state distributions into association testing without requiring uniform developmental coverage.

#### 1.5 Supplementary Note 1. Unweighted genetic association and its relationship to SPINE

The non-heterogeneity-weighted U-statistic (NHU), denoted by $U_S$ in Section 2.2, evaluates genetic association with donor-level expression without using cellular-state information. It provides the unweighted formulation of the SPINE framework and a natural reference against which the contribution of pseudotime-distribution weighting can be investigated. Here, unweighted refers to the absence of cellular-state similarity weights, rather than the absence of a genetic similarity kernel. For a given gene and trajectory, let $n$ denote the number of independent donors, $Y_i$ the normalized donor-level pseudobulk log-CPM expression of donor $i$, and $R_i = \mathrm{rank}(Y_i)$ its rank across donors, with average ranks assigned to ties. Let $\mathbf{r} = (r_1, \ldots, r_n)^\top$ denote the standardized covariate-adjusted rank vector obtained as described in Section 2.3 and Supplementary Note 3. For a candidate set of $K$ variants, let $\mathbf{G}_i = (g_{i1}, \ldots, g_{iK})^\top$ denote the corresponding alternate-allele dosage vector, where $g_{ik} \in \{0, 1, 2\}$, and let $\bar{g}_k = n^{-1} \sum_{i=1}^{n} g_{ik}$. The expression and genetic similarity kernels are defined as

$$h(R_i, R_j) = r_i r_j, \qquad s(\mathbf{G}_i, \mathbf{G}_j) = \sum_{k=1}^{K} (g_{ik} - \bar{g}_k)(g_{jk} - \bar{g}_k). \tag{1}$$

The genetic kernel is a centered dosage cross-product and, unlike a conventional standardized genomic relationship matrix[11], does not divide genotype dosages by allele-frequency-dependent standard deviations. For a single SNP ($K = 1$), the genetic kernel reduces to $(g_i - \bar{g})(g_j - \bar{g})$. Adapting the weighted U-statistic framework of Wei et al.[12;13] using the centered genotype kernel defined above, NHU is defined as

$$U_S = 2 \sum_{1 \le i < j \le n} s(\mathbf{G}_i, \mathbf{G}_j) h(R_i, R_j) = \mathbf{r}^\top \mathbf{W}_S \mathbf{r}, \tag{2}$$

where

$$(\mathbf{W}_S)_{ij} = \begin{cases} s(\mathbf{G}_i, \mathbf{G}_j), & i \neq j, \\ 0, & i = j. \end{cases} \tag{3}$$

The factor of two accounts for the symmetry of the off-diagonal entries in the quadratic form; no additional normalization by the number of donor pairs is applied. The zero diagonal excludes within-donor self-comparisons. A pair contributes positively when its genetic and expression similarity kernels have the same sign and negatively when their signs differ. The statistic therefore measures concordance between genetic similarity and covariate-adjusted expression similarity at the donor level.

**Equivalent computational representation:** Let $\mathbf{X}$ be the $n \times K$ centered genotype matrix, with entries $X_{ik} = g_{ik} - \bar{g}_k$. The unweighted matrix can be written as

$$\mathbf{W}_S = \mathbf{X}\mathbf{X}^\top - \mathrm{diag}\left( \sum_k X_{1k}^2, \ldots, \sum_k X_{nk}^2 \right).$$

Consequently,

$$U_S = \sum_{k=1}^{K} \left[ \left( \sum_{i=1}^{n} X_{ik} r_i \right)^2 - \sum_{i=1}^{n} X_{ik}^2 r_i^2 \right].$$

For the individual SNP-gene associations considered in this study, write $x_i = g_i - \bar{g}$ and $\mathbf{x} = (x_1, \ldots, x_n)^\top$. Then

$$\mathbf{W}_S = \mathbf{x}\mathbf{x}^\top - \mathrm{diag}(x_1^2, \ldots, x_n^2), \tag{4}$$

and

$$U_S = \left( \sum_{i=1}^{n} x_i r_i \right)^2 - \sum_{i=1}^{n} x_i^2 r_i^2. \tag{5}$$

The observed statistic can therefore be evaluated in $\mathcal{O}(n)$ operations once the centered genotype and standardized rank vectors are available, without explicitly storing the $n \times n$ matrix.

**Relationship to the heterogeneity-weighted formulation:** SPINE incorporates interindividual differences in cellular-state composition by introducing the pairwise similarity weights $\kappa_{ij}$ into the same genetic association statistic:

$$U_D = 2 \sum_{1 \le i < j \le n} \kappa_{ij} s(\mathbf{G}_i, \mathbf{G}_j) h(R_i, R_j), \qquad \kappa_{ij} = \exp\{-d(T_i, T_j)\}. \tag{6}$$

Here $d(T_i, T_j)$ is a distance between the empirical pseudotime distributions of donors $i$ and $j$ (Supplementary Note 2). With $\kappa_{ii} = 1$ and $\mathbf{K} = (\kappa_{ij})$, the heterogeneity-weighted U-statistic (HWU) has weight matrix $\mathbf{W}_D = \mathbf{K} \odot \mathbf{W}_S$, where $\odot$ is the Hadamard product. NHU is recovered by setting $\kappa_{ij} = 1$ for all donor pairs, including the limiting case in which their empirical pseudotime distributions are identical. When the donor set, expression ranks and covariates are held fixed, this gives $U_D = U_S$ and identical reference distributions. Both statistics assess genetic association with donor-level pseudobulk expression conditional on specified covariates, using the upper-tail inference procedure in Supplementary Note 3. Reversing the allele coding of a single SNP leaves its centered genotype cross-product unchanged; neither statistic estimates the direction or magnitude of a genetic effect. NHU can recover associations generated by constant or state-dependent genetic regulation, and HWU can be applied directly to eligible SNP-gene pairs without requiring preliminary NHU significance. A significant HWU association, or a difference in significance between NHU and HWU, does not by itself establish genotype-by-pseudotime interaction. The two formulations differ in how donor-pair comparisons contribute to genetic association discovery, not in an explicit hypothesis concerning temporal variation of genetic effects.

#### 1.6 Supplementary Note 2. Donor-specific pseudotime distributions and cellular-state similarity

Asynchronous cellular progression can lead to differences in the location, dispersion and shape of cellular-state distributions across individuals even when they are sampled at the same chronological time. In SPINE, expression is summarized at the donor level, whereas cellular-state composition is represented using the empirical distribution of all retained cell-level pseudotime measurements for each donor. This separation enables cellular-state information to enter the association statistic without requiring expression to be reconstructed along pseudotime.

**Representation on a common pseudotime scale:** Let $t_{ic}^{\mathrm{raw}}$ denote the pseudotime measurement of cell $c = 1, \ldots, m_i$ from donor $i$, with $m_i > 0$. For a given trajectory, let $t_{\min}$ and $t_{\max}$ be the minimum and maximum pseudotime values across all retained cells, respectively. Define the globally normalized pseudotime as

$$t_{ic} = \begin{cases} (t_{ic}^{\mathrm{raw}} - t_{\min})/(t_{\max} - t_{\min}), & t_{\max} > t_{\min}, \\ 0, & t_{\max} = t_{\min}. \end{cases}$$

Normalization is performed across the retained cells of the trajectory, rather than separately within each donor, to preserve between-donor differences in developmental progression. Let $T_i = (t_{i1}, \ldots, t_{im_i})$ and define the empirical cumulative distribution function (CDF)

$$\widehat{F}_i(t) = \frac{1}{m_i} \sum_{c=1}^{m_i} \mathbb{I}(t_{ic} \le t), \qquad t \in [0, 1].$$

Each donor contributes a probability distribution of total mass one, regardless of its cellular sampling depth. The CDF represents the relative occupancy of cellular states and permits comparisons between donors with different cell counts or incomplete trajectory coverage. This normalization does not imply equal precision of the empirical distributions; estimates based on very few cells may be less representative of the underlying cellular-state population.

**Distributional distances:** The primary distance used in SPINE is the first Wasserstein distance. For univariate probability distributions, it is equivalently the integrated absolute difference between their CDFs[14]:

$$d_W(T_i, T_j) = \int_0^1 \left| \widehat{F}_i(t) - \widehat{F}_j(t) \right| \, dt. \tag{7}$$

This distance incorporates both the amount of probability mass that differs between donor distributions and the separation of that mass along the common pseudotime coordinate. It can be evaluated without choosing pseudotime intervals. In particular, if $0 = b_0 < b_1 < \cdots < b_L = 1$ are the sorted distinct values in the union of the two donors' normalized pseudotimes and the endpoints $\{0, 1\}$, the empirical CDFs are constant between consecutive breakpoints, giving the exact representation

$$d_W(T_i, T_j) = \sum_{\ell=0}^{L-1} (b_{\ell+1} - b_\ell) \left| \widehat{F}_i(b_\ell) - \widehat{F}_j(b_\ell) \right|.$$

Thus the distance uses observed values rather than predefined bins. An alternative is the Kolmogorov-Smirnov (KS) distance:

$$d_{\mathrm{KS}}(T_i, T_j) = \sup_{t \in [0,1]} \left| \widehat{F}_i(t) - \widehat{F}_j(t) \right|. \tag{8}$$

Whereas the Wasserstein distance summarizes discrepancy across the full pseudotime domain, the KS distance measures the maximum difference between the CDFs. The first Wasserstein distance is the primary choice in the main manuscript; the KS distance is presented as an alternative construction.

**Why compare distributions rather than mean pseudotime:** Write $\bar{t}_i = m_i^{-1} \sum_c t_{ic}$ for mean pseudotime. Since $\bar{t}_i = \int_0^1 \{1 - \widehat{F}_i(t)\} \, dt$, the triangle inequality implies

$$|\bar{t}_i - \bar{t}_j| = \left| \int_0^1 \{\widehat{F}_j(t) - \widehat{F}_i(t)\} \, dt \right| \leq d_W(T_i, T_j).$$

Consequently, donors with similar mean pseudotime can nevertheless exhibit substantial distributional differences. As an illustrative example, a donor whose cells are all located at pseudotime 0.5 and a donor whose cells are equally distributed between pseudotimes 0 and 1 have identical means but a Wasserstein distance of 0.5. The distributional representation therefore distinguishes differences in cellular-state occupancy that are not captured by mean pseudotime. This property provides the mathematical basis for the empirical comparison of mean pseudotime differences and Wasserstein distances in Figure 1E of the main manuscript.

**Cellular-state similarity weights:** Following the heterogeneity-weighted U-statistic principle[13], distances are transformed into nonnegative donor-pair weights using

$$\kappa_{ij} = \exp\{-d(T_i, T_j)\}, \quad i \neq j, \qquad \kappa_{ii} = 1,$$

where $d = d_W$ in the primary analysis. This produces a symmetric $n \times n$ similarity matrix $\mathbf{K}$. Since both distances lie in $[0, 1]$ on the normalized pseudotime domain, their corresponding weights satisfy $e^{-1} \leq \kappa_{ij} \leq 1$. Identical empirical distributions receive weight one, while increasingly dissimilar distributions receive progressively smaller relative weights. No donor pair is removed solely on the basis of its pseudotime distance. Self-comparisons remain excluded by the zero diagonal of $\mathbf{W}_D = \mathbf{K} \odot \mathbf{W}_S$. For a fixed trajectory, retained cell and donor set, and distance definition, the similarity matrix is independent of the individual candidate SNP-gene pair and can be reused across association tests. The HDC application illustrates the motivation for this construction: appreciable interindividual variation in pseudotime distributions persisted even among donors with extensive cellular sampling (Section 3.1 of the main manuscript). Although pseudotime intervals were used in real-data preprocessing and estimation of cell-line principal components, the SPINE similarity matrix itself was constructed from continuous cell-level pseudotime measurements (Sections 2.6-2.8). These weights characterize observed cellular-state composition; they do not estimate gene-specific effect trajectories, correct cellular-composition confounding by themselves, or guarantee improved power for every regulatory architecture. Their interpretation depends on the biological validity of the shared pseudotime coordinate and the quality and representativeness of the observed cells.

#### 1.7 Supplementary Note 3. Covariate adjustment and statistical inference

SPINE uses a common quadratic-form inference procedure for the NHU and HWU association statistics. Let $a \in \{S, D\}$ index the corresponding formulation, with symmetric zero-diagonal genetic weight matrix $\mathbf{W}_a$. The association null concerns genetic association with donor-level expression conditional on the specified covariates; it is not a null hypothesis of constant genetic effects across pseudotime.

**Covariate-adjusted expression ranks:** Let $\mathbf{R} = (R_1, \ldots, R_n)^\top$ denote the vector of donor-level expression ranks and let $\mathbf{Z}$ be an $n \times q$ full-column-rank design matrix containing an intercept and prespecified donor-level covariates, with $q < n$. Define

$$
\begin{aligned}
\mathbf{M} &= \mathbf{I}_n - \mathbf{Z}(\mathbf{Z}^\top \mathbf{Z})^{-1}\mathbf{Z}^\top, \\
\widehat{\sigma}_R^2 &= \frac{\mathbf{R}^\top \mathbf{M}\mathbf{R}}{n - q}, \qquad \mathbf{r} = \frac{\mathbf{M}\mathbf{R}}{\widehat{\sigma}_R}.
\end{aligned}
\tag{9}
$$

The residual projection matrix $\mathbf{M}$ is symmetric and idempotent, with rank $\nu = n - q$. For positive residual rank variance, $\mathbf{M}\mathbf{r} = \mathbf{r}$, $\mathbf{Z}^\top \mathbf{r} = \mathbf{0}$ and $\mathbf{r}^\top \mathbf{r} = \nu$. The observed statistic is

$$
U_a = \mathbf{r}^\top \mathbf{W}_a \mathbf{r} = 2 \sum_{1 \le i < j \le n} (\mathbf{W}_a)_{ij} r_i r_j.
$$

With an intercept alone, the rank adjustment reduces to centering and scaling across donors. In the HDC analyses, the covariate design includes sex and the first ten trajectory-specific cell-line principal components, as described in Section 2.8.

**Projected quadratic-form reference distribution:** Following the asymptotic weighted U-statistic reference approximation[12;13], inference treats the observed genetic weight and projection matrices as fixed and uses the spectrum of

$$
\mathbf{A}_a = \mathbf{M}\mathbf{W}_a\mathbf{M}.
$$

To motivate this construction, let $\mathbf{Q}$ be an $n \times \nu$ matrix with orthonormal columns spanning the residual space, such that $\mathbf{Q}\mathbf{Q}^\top = \mathbf{M}$ and $\mathbf{Q}^\top \mathbf{Q} = \mathbf{I}_\nu$. Under an idealized Gaussian working reference, a residual score vector with mean zero and covariance $\mathbf{M}$ can be represented as $\mathbf{r}_0 = \mathbf{Q}\mathbf{z}$, where $\mathbf{z} \sim N_\nu(\mathbf{0}, \mathbf{I}_\nu)$. Thus

$$
\mathbf{r}_0^\top \mathbf{W}_a \mathbf{r}_0 = \mathbf{z}^\top (\mathbf{Q}^\top \mathbf{W}_a \mathbf{Q}) \mathbf{z}.
$$

An orthogonal eigendecomposition of the symmetric matrix $\mathbf{Q}^\top \mathbf{W}_a \mathbf{Q}$ yields a weighted sum of independent chi-squared variables with one degree of freedom. Its nonzero eigenvalues coincide, including multiplicities, with those of $\mathbf{A}_a$, because $\mathbf{A}_a = \mathbf{Q}(\mathbf{Q}^\top \mathbf{W}_a \mathbf{Q})\mathbf{Q}^\top$. Accordingly, the reference approximation adopted in Section 2.4 is

$$
U_a \overset{\text{approx.}}{\sim} \sum_{\ell=1}^{n} \lambda_{a\ell} \chi^2_{1,\ell}, \qquad \lambda_{a\ell} \in \operatorname{eig}(\mathbf{M}\mathbf{W}_a\mathbf{M}), \tag{10}
$$

where the eigenvalues are counted with multiplicity and the chi-squared variables are mutually independent. Although $\mathbf{W}_a$ has zero diagonal, its projection need not have zero trace or be positive semidefinite. Consequently, both positive and negative eigenvalues must be retained in the signed chi-squared reference sum; exactly zero eigenvalues contribute nothing. The reference sum is not centered by subtracting its expectation and uses the same scale as the unnormalized observed pairwise statistic.

**Association $p$ values and multiple testing:** For the observed statistic $u_a$, the association $p$ value is the upper-tail probability

$$
p_a = \Pr\left( \sum_{\ell=1}^{n} \lambda_{a\ell} \chi^2_{1,\ell} \ge u_a \right). \tag{11}
$$

This probability is evaluated numerically using Davies' method[15], which accommodates linear combinations of chi-squared random variables with signed coefficients. Large positive statistics relative to their corresponding reference distributions provide evidence against the association null. For HWU, the projected spectrum is calculated using the weighted genetic matrix $\mathbf{W}_D$ rather than the unweighted matrix $\mathbf{W}_S$; the shared pseudotime similarity matrix alone does not determine the reference distribution for individual variants.

### 2 Supplementary Figures

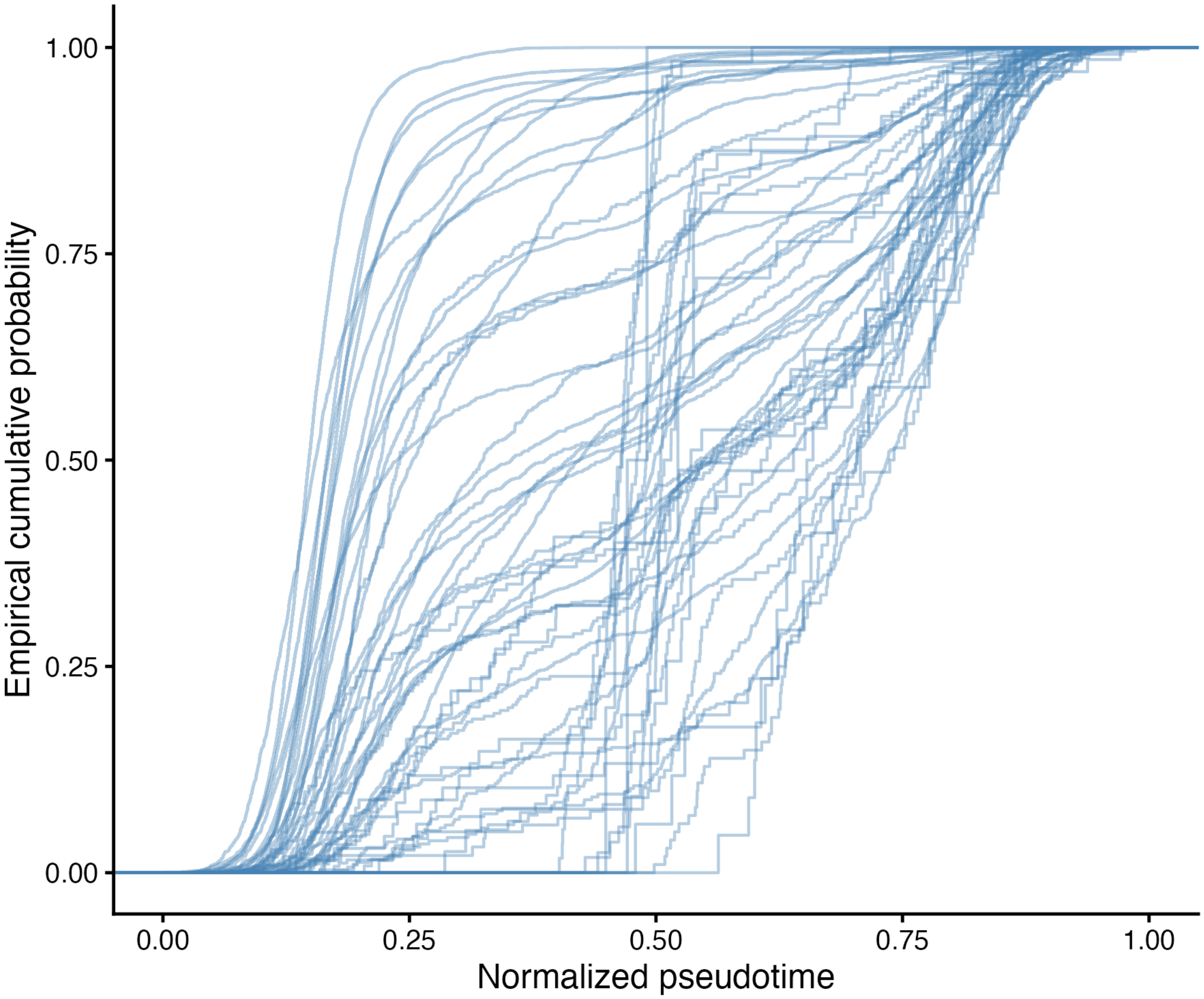

**SFigure** 1: Empirical cumulative distribution functions of normalized pseudotime for individual donors, illustrating differences in the location, dispersion, and shape of donor-specific cellular-state distributions.

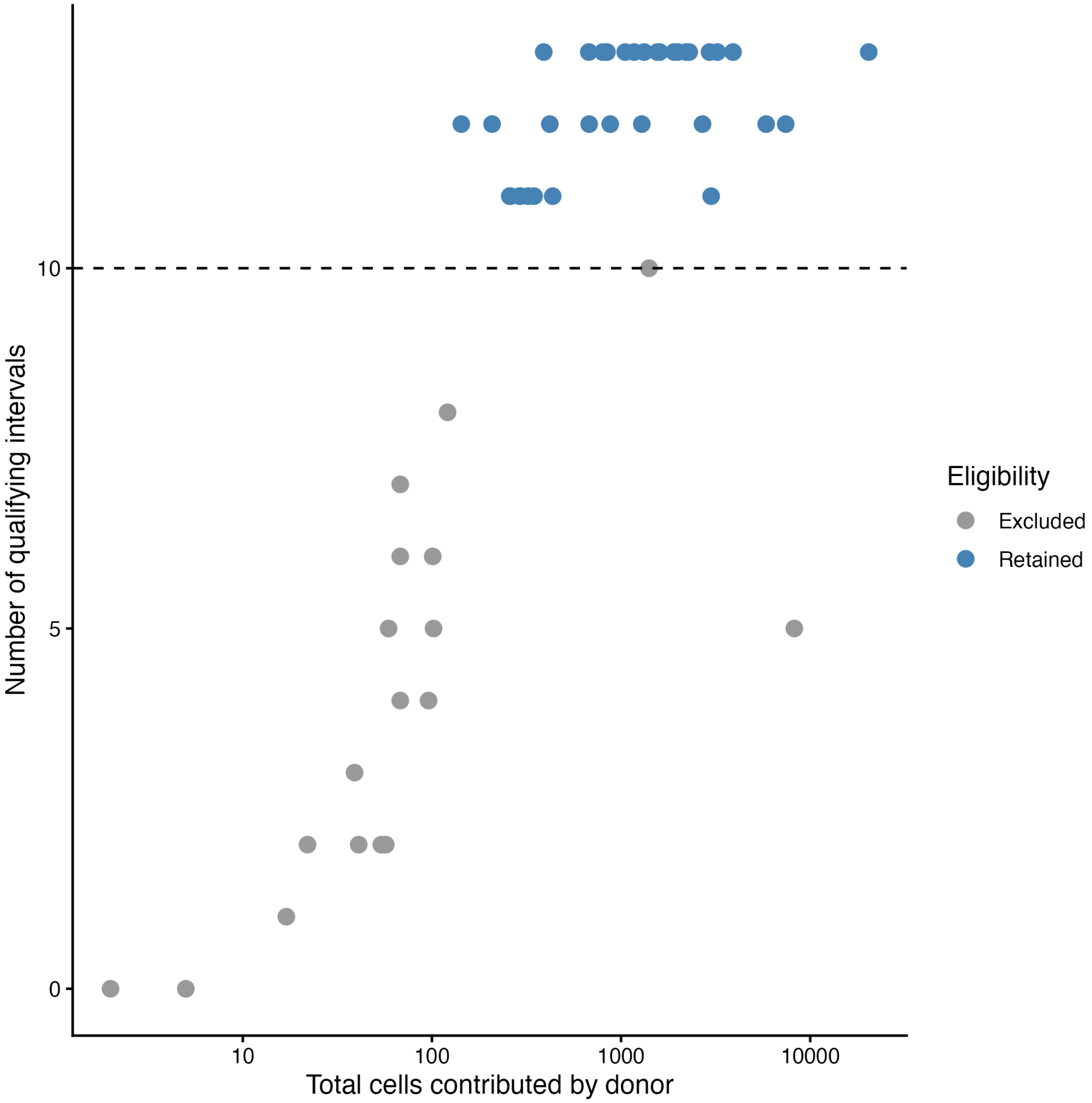

**SFigure** 2: Relationship between the total number of cells contributed by each donor and the number of pseudotime intervals containing at least five cells. The dashed horizontal line denotes the coverage threshold used in the original dynamic eQTL analysis, whereby donors represented in ten or fewer qualifying intervals were excluded.

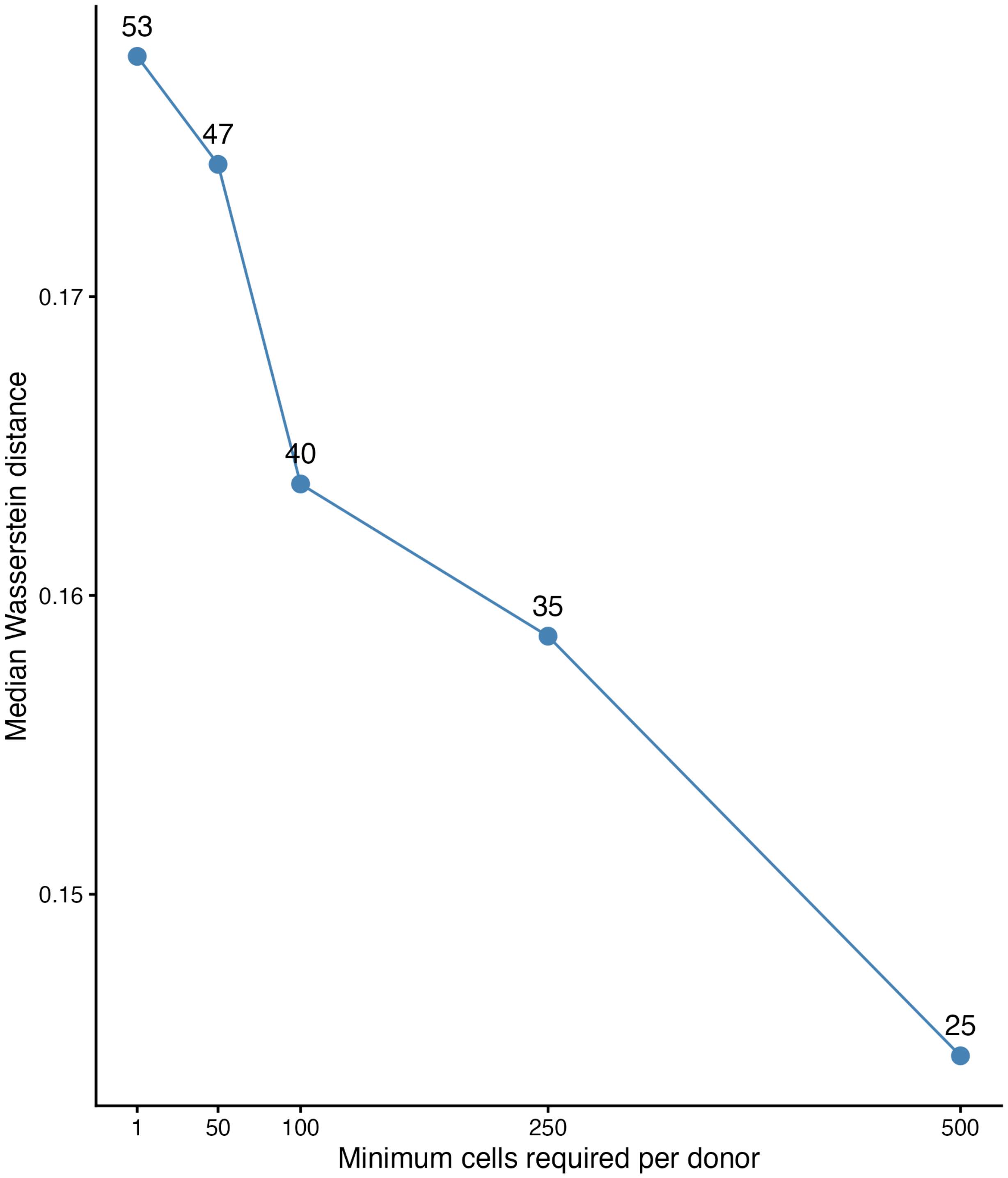

**SFigure** 3: Median pairwise Wasserstein distance between empirical donor-specific pseudotime distributions following progressive increases in the minimum number of cells required per donor. Numbers above the points indicate the number of retained donors at each cellular sampling threshold.

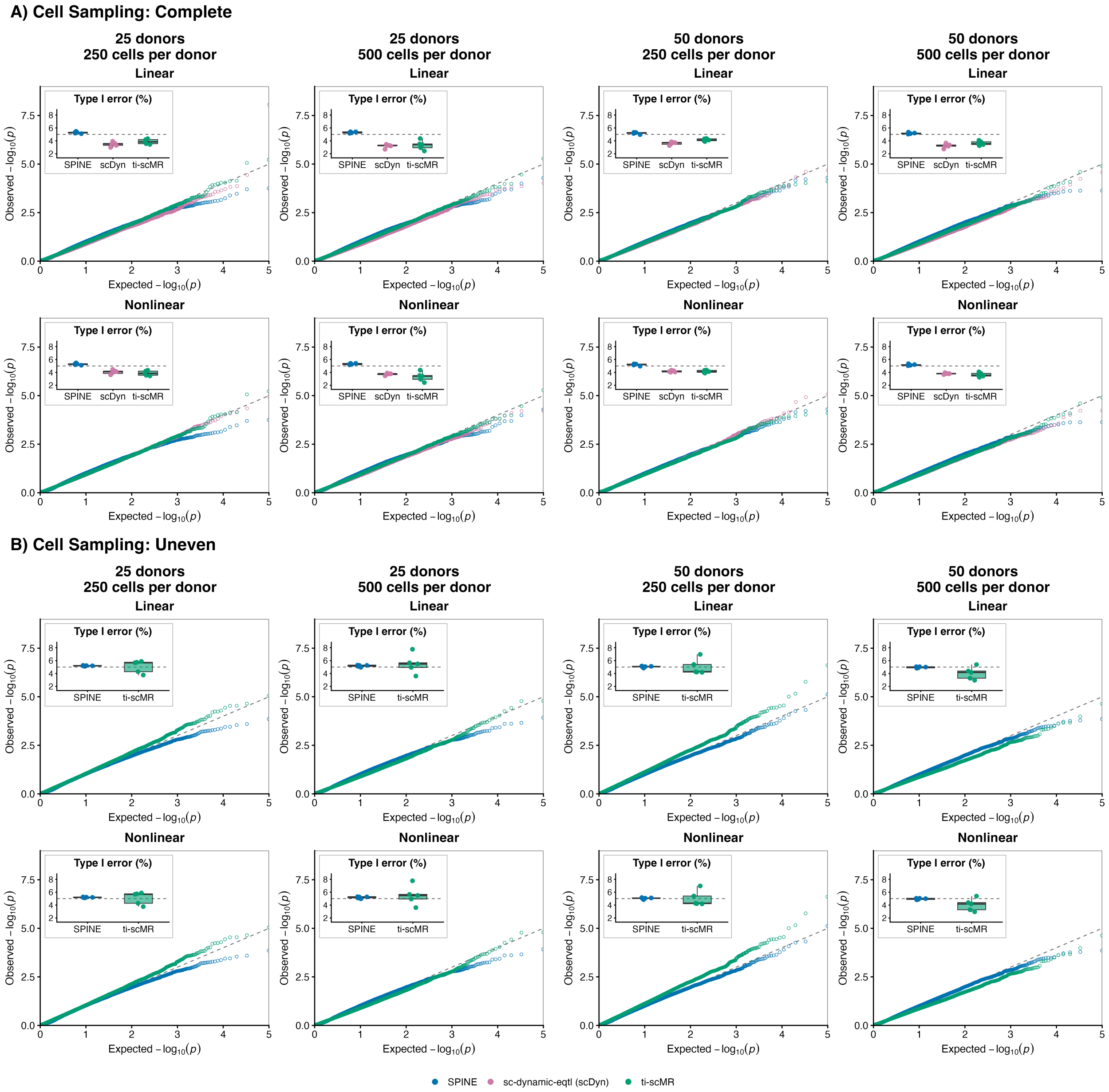

**SFigure** 4: **Statistical null calibration of dynamic eQTL methods under complete and uneven cellular sampling.** Quantile-quantile (QQ) plots comparing the distributions of observed raw $p$-values for SPINE, sc-dynamic-eqtl (scDyn), and ti-scMR under null simulations with no causal eQTL associations. Results are presented for linear and nonlinear dynamic settings under **A)** complete and **B)** uneven cellular sampling, with varying numbers of donors (25 and 50) and cells per donor (250 and 500), and 50 candidate SNPs per gene. QQ plots are generated using the first simulation replicate, with the dashed diagonal indicating the expected distribution under a well-calibrated null model. Inset boxplots summarize empirical type I error rates across five independent simulation replicates, with individual points representing replicate-specific estimates and the horizontal dashed line indicating the nominal significance level of 5%. Results for sc-dynamic-eqtl could not be obtained under uneven sampling because the method requires binning cells along pseudotime, and no pseudotime bin contained sufficient cells from all donors to perform the analysis.

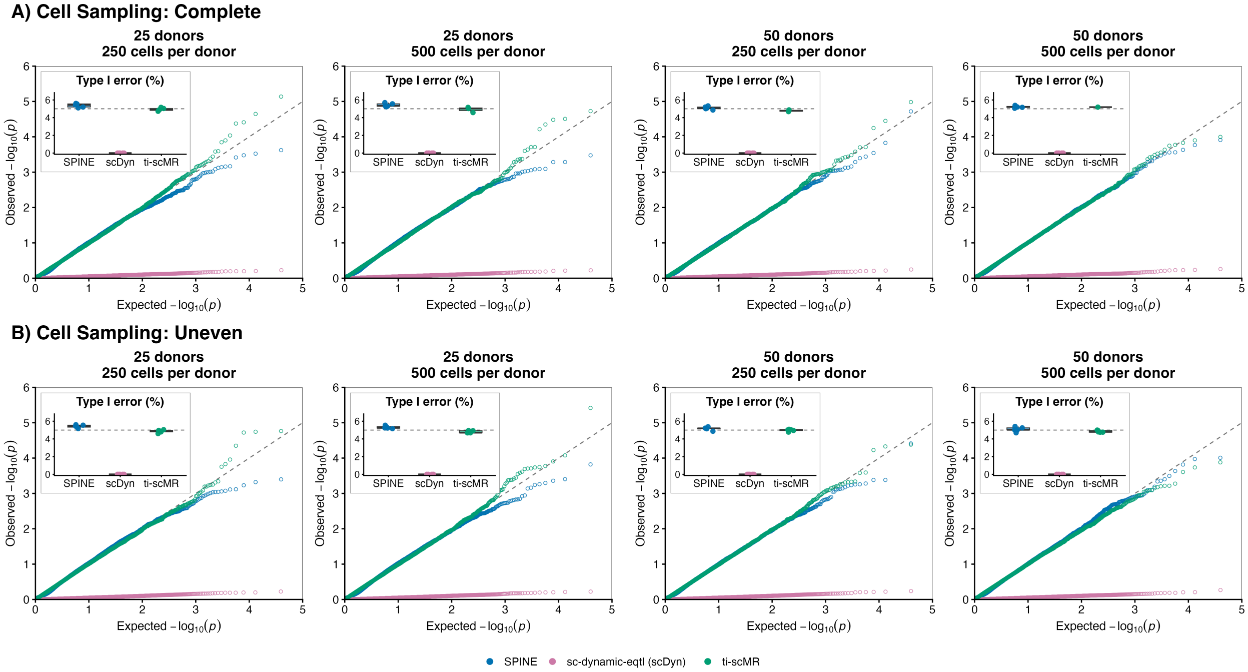

**SFigure** 5: **Statistical null calibration of static eQTL methods under complete and uneven cellular sampling.** Quantile-quantile (QQ) plots comparing the distributions of observed raw $p$-values for SPINE, sc-dynamic-eqtl (scDyn), and ti-scMR under null simulations with no causal eQTL associations. Results are presented under **A)** complete and **B)** uneven cellular sampling, with varying numbers of donors (25 and 50) and cells per donor (250 and 500), and 20 candidate SNPs per gene. QQ plots are generated using the first simulation replicate, with the dashed diagonal indicating the expected distribution under a well-calibrated null model. Inset boxplots summarize empirical type I error rates across five simulation replicates, with individual points representing available replicate-specific estimates and the horizontal dashed line indicating the nominal significance level of 5%.

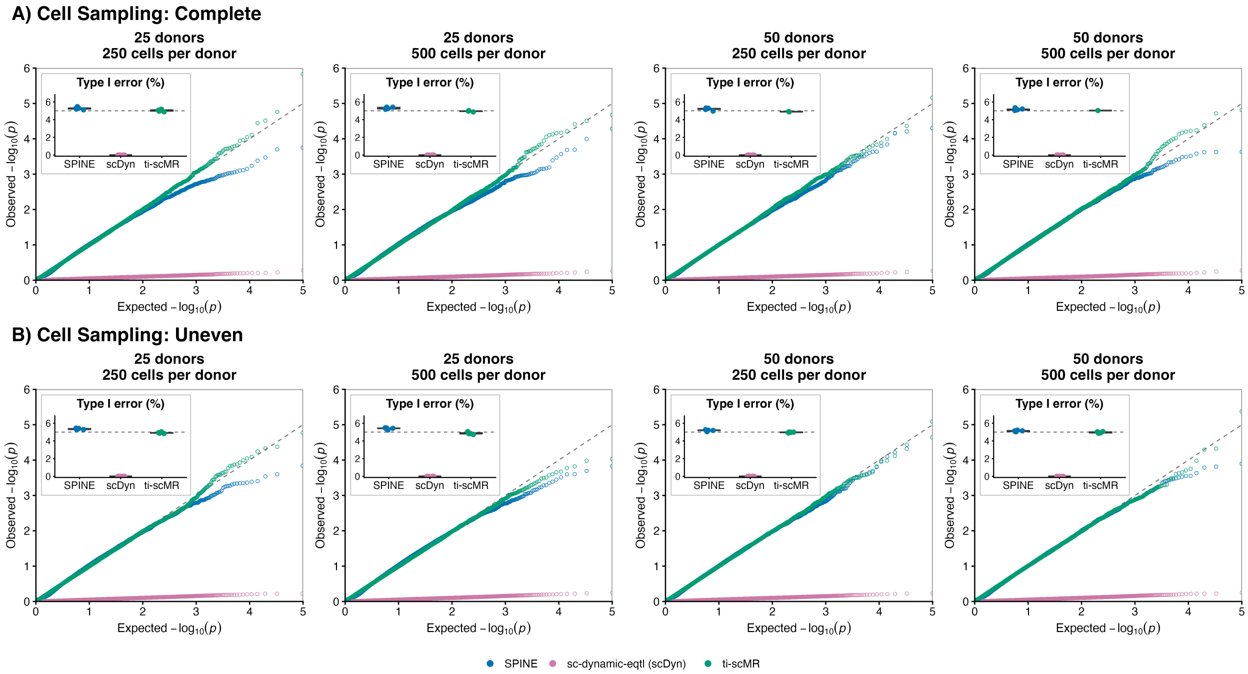

**SFigure** 6: **Statistical null calibration of static eQTL methods under complete and uneven cellular sampling.** Quantile-quantile (QQ) plots comparing the distributions of observed raw $p$-values for SPINE, sc-dynamic-eqtl (scDyn), and ti-scMR under null simulations with no causal eQTL associations. Results are presented under **A)** complete and **B)** uneven cellular sampling, with varying numbers of donors (25 and 50) and cells per donor (250 and 500), and 50 candidate SNPs per gene. QQ plots are generated using the first simulation replicate, with the dashed diagonal indicating the expected distribution under a well-calibrated null model. Inset boxplots summarize empirical type I error rates across five simulation replicates, with individual points representing available replicate-specific estimates and the horizontal dashed line indicating the nominal significance level of 5%.

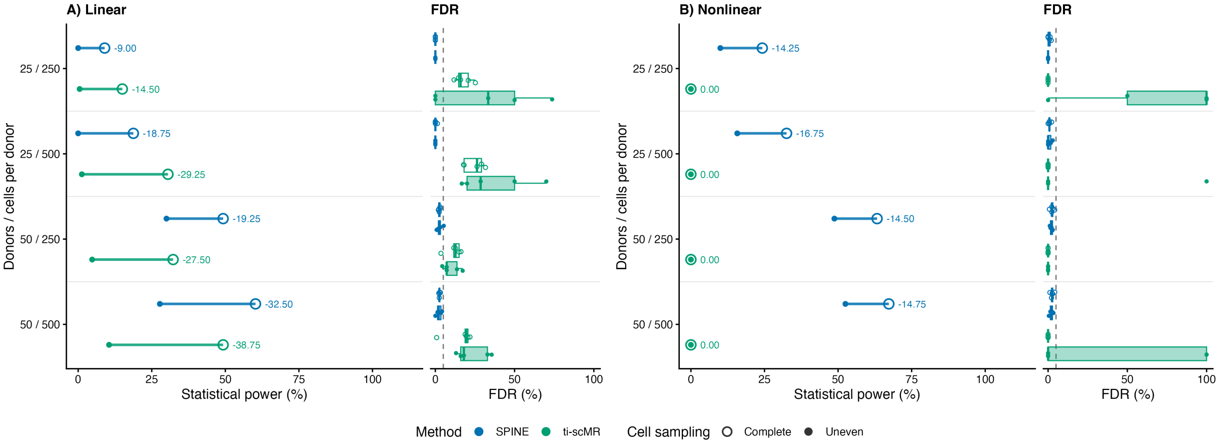

**Median performance across simulation replicates**

| Simulation scenario | | | | SPINE | | | | sc-dynamic-eqtl | | | | ti-scMR | | | |
| --- | --- | --- | --- | --- | --- | --- | --- | --- | --- | --- | --- | --- | --- | --- | --- |
| **Sampling** | **Effect** | **Donors** | **Cells/Donor** | **Power** | **FDR** | **MCC** | **AUROC** | **Power** | **FDR** | **MCC** | **AUROC** | **Power** | **FDR** | **MCC** | **AUROC** |
| Complete | Linear | 25 | 250 | 9.00 | 0.000 | 0.299 | 0.889 | 6.00 | 0.031 | 0.234 | 0.764 | 15.00 | 0.159 | 0.357 | 0.815 |
| Complete | Linear | 25 | 500 | 18.75 | 0.000 | 0.432 | 0.917 | 12.75 | 0.038 | 0.349 | 0.819 | 30.50 | 0.263 | 0.476 | 0.863 |
| Complete | Linear | 50 | 250 | 49.25 | 0.025 | 0.690 | 0.938 | 21.75 | 0.041 | 0.457 | 0.848 | 32.25 | 0.127 | 0.530 | 0.867 |
| Complete | Linear | 50 | 500 | 60.25 | 0.025 | 0.762 | 0.954 | 33.50 | 0.028 | 0.571 | 0.895 | 49.25 | 0.194 | 0.618 | 0.907 |
| Complete | Nonlinear | 25 | 250 | 24.25 | 0.009 | 0.486 | 0.923 | 0.00 | 0.000 | 0.000 | 0.537 | 0.00 | 0.000 | 0.000 | 0.505 |
| Complete | Nonlinear | 25 | 500 | 32.50 | 0.008 | 0.564 | 0.933 | 0.00 | 0.000 | 0.000 | 0.566 | 0.00 | 0.000 | 0.000 | 0.489 |
| Complete | Nonlinear | 50 | 250 | 63.25 | 0.023 | 0.780 | 0.960 | 0.00 | 0.000 | 0.000 | 0.609 | 0.00 | 0.000 | 0.000 | 0.515 |
| Complete | Nonlinear | 50 | 500 | 67.25 | 0.026 | 0.807 | 0.968 | 0.00 | 0.000 | 0.000 | 0.647 | 0.00 | 0.000 | 0.000 | 0.521 |
| Uneven | Linear | 25 | 250 | 0.00 | 0.000 | 0.000 | 0.807 | -- | -- | -- | -- | 0.50 | 0.333 | 0.056 | 0.692 |
| Uneven | Linear | 25 | 500 | 0.00 | 0.000 | 0.000 | 0.818 | -- | -- | -- | -- | 1.25 | 0.286 | 0.094 | 0.706 |
| Uneven | Linear | 50 | 250 | 30.00 | 0.024 | 0.539 | 0.892 | -- | -- | -- | -- | 4.75 | 0.071 | 0.202 | 0.757 |
| Uneven | Linear | 50 | 500 | 27.75 | 0.020 | 0.525 | 0.890 | -- | -- | -- | -- | 10.50 | 0.180 | 0.285 | 0.808 |
| Uneven | Nonlinear | 25 | 250 | 10.00 | 0.000 | 0.315 | 0.887 | -- | -- | -- | -- | 0.00 | 1.000 | -0.000 | 0.511 |
| Uneven | Nonlinear | 25 | 500 | 15.75 | 0.000 | 0.396 | 0.888 | -- | -- | -- | -- | 0.00 | 0.000 | 0.000 | 0.515 |
| Uneven | Nonlinear | 50 | 250 | 48.75 | 0.021 | 0.691 | 0.935 | -- | -- | -- | -- | 0.00 | 0.000 | 0.000 | 0.528 |
| Uneven | Nonlinear | 50 | 500 | 52.50 | 0.022 | 0.716 | 0.928 | -- | -- | -- | -- | 0.00 | 0.000 | 0.000 | 0.518 |

Power is reported as a percentage; FDR, MCC and AUROC as decimals. Dashes indicate unavailable results.

**SFigure** 7: **Impact of uneven cellular-state sampling on dynamic eQTL discovery.** Performance of SPINE, sc-dynamic-eqtl and ti-scMR under simulated dynamic regulatory architectures with 50 candidate SNPs per gene and two causal SNPs per causal gene. **A)** Linear and **B)** nonlinear dynamic regulation. Dumbbell plots compare median statistical power across five simulation replicates under complete (open circles) and uneven (filled circles) cellular-state sampling for different combinations of donor sample size and cellular sampling depth. Numerical annotations indicate the difference in median power between uneven and complete sampling, expressed in percentage points, with negative values indicating a reduction in power. Adjacent boxplots show the distribution of false discovery proportions across five simulation replicates, with unfilled and filled boxes representing complete and uneven sampling, respectively. Individual points represent simulation replicates, and dashed vertical lines indicate the nominal false discovery rate (FDR) threshold of 5%. The accompanying table summarizes median statistical power, FDR, Matthews correlation coefficient score (MCC) and area under the receiver operating characteristic curve (AUROC) across simulation replicates. Power is expressed as a percentage, whereas the remaining metrics are reported as decimals. Dashes indicate unavailable sc-dynamic-eqtl results under uneven sampling because the method requires binning cells along pseudotime, and no pseudotime bin contained sufficient cells from all donors to perform the analysis.

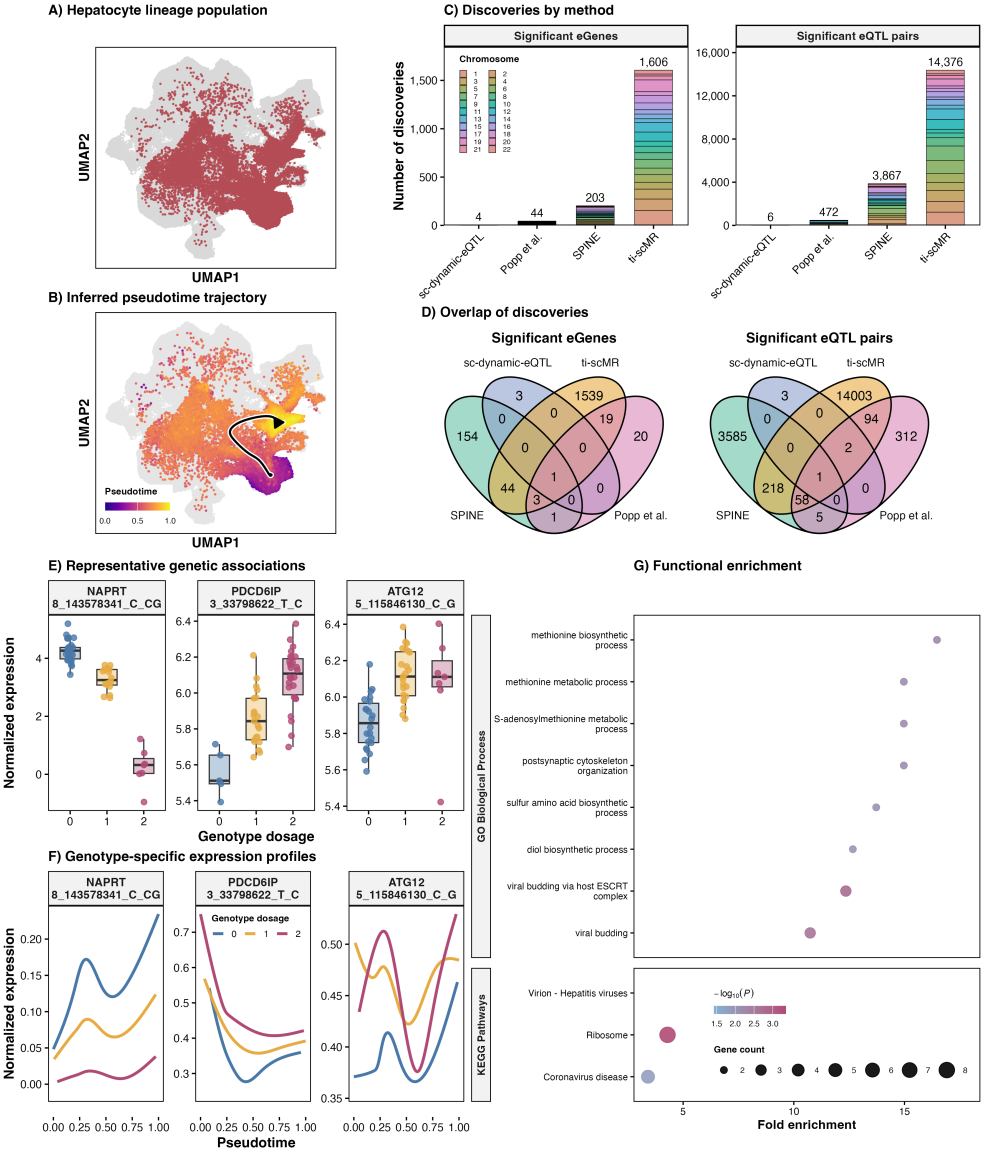

**SFigure** 8: **Pseudotime-informed genetic association mapping along the hepatocyte differentiation trajectory.** **A)** UMAP visualization of the heterogeneous differentiating culture (HDC) dataset, highlighting cells assigned to the hepatocyte differentiation trajectory in red, with the remaining cells shown in gray. **B)** Visualization of the original inferred hepatocyte differentiation trajectory, with cells colored according to normalized pseudotime and the arrow indicating the direction of developmental progression. **C)** Chromosome-wise distribution of significant eGenes and cis variant-gene associations identified by SPINE, sc-dynamic-eQTL, and ti-scMR, alongside the published dynamic eQTL discoveries of Popp et al.[6]. **D)** Overlap of significant eGenes and variant-gene associations across methods. **E)** Donor-level normalized pseudobulk expression stratified by genotype dosage for three representative associations uniquely identified by SPINE. Individual points represent donors, central lines indicate medians, boxes represent the interquartile range, and whiskers extend to the most extreme observations within 1.5 times the interquartile range. **F)** Continuous genotype-specific expression profiles for the corresponding associations across normalized pseudotime. **G)** Gene Ontology biological process and KEGG pathway over-representation analyses of eGenes uniquely identified by SPINE, Dot size represents the number of contributing genes, color indicates the negative logarithm of the nominal $P$-value, and the horizontal axis represents fold enrichment.

### 3 Supplementary Tables

**STable** 1: Simulation scenarios and parameter settings used to evaluate SPINE and competing eQTL mapping methods under different genetic effect patterns and cellular sampling strategies.

| Parameter | Values |
| --- | --- |
| Number of donors | 25, 50 |
| Cells per donor | 250, 500 |
| Number of genes | 1,000 |
| Number of simulated SNPs | 10,000 |
| Candidate SNPs per gene | 20, 50 |
| Regulated genes (Null Simulations) | 0 |
| Regulated genes (Power Simulations) | 20% |
| Causal SNPs per regulated gene | 2 |
| Genetic effect patterns | Null, static, linear, nonlinear |
| Cell sampling strategies | Complete, uneven |
| Number of replicates | 5 |

**STable** 2: **Performance comparison of static eQTL methods.** Performance of SPINE, sc-dynamic-eqtl, and ti-scMR was evaluated using static eQTL simulations with 20 candidate SNPs per gene and two causal SNPs per causal gene under complete and uneven cellular-state sampling, with 25 or 50 donors and 250 or 500 cells per donor. Power is reported as a percentage (two decimal places); other metrics are reported as decimals (three decimal places).

| **Simulation scenario** | | | **SPINE** | | | | **sc-dynamic-eqtl** | | | | **ti-scMR** | | | |
| --- | --- | --- | --- | --- | --- | --- | --- | --- | --- | --- | --- | --- | --- | --- |
| **Sampling** | **Donors** | **Cells per Donor** | **Power** | **FDR** | **MCC** | **AUROC** | **Power** | **FDR** | **MCC** | **AUROC** | **Power** | **FDR** | **MCC** | **AUROC** |
| Complete | 25 | 250 | 37.50 | 0.013 | 0.604 | 0.925 | 0.00 | 0.000 | 0.000 | 0.788 | 50.75 | 0.060 | 0.687 | 0.924 |
| Complete | 25 | 500 | 42.00 | 0.011 | 0.640 | 0.936 | 0.25 | 0.000 | 0.049 | 0.832 | 54.62 | 0.056 | 0.714 | 0.936 |
| Complete | 50 | 250 | 69.00 | 0.028 | 0.816 | 0.964 | 2.25 | 0.000 | 0.149 | 0.859 | 73.12 | 0.057 | 0.827 | 0.963 |
| Complete | 50 | 500 | 74.00 | 0.035 | 0.830 | 0.974 | 11.75 | 0.000 | 0.340 | 0.915 | 77.25 | 0.059 | 0.850 | 0.969 |
| Uneven | 25 | 250 | 28.25 | 0.009 | 0.523 | 0.896 | 0.00 | 0.000 | 0.000 | 0.713 | 29.25 | 0.040 | 0.518 | 0.880 |
| Uneven | 25 | 500 | 30.25 | 0.016 | 0.546 | 0.902 | 0.00 | 0.000 | 0.000 | 0.753 | 35.00 | 0.037 | 0.565 | 0.898 |
| Uneven | 50 | 250 | 58.75 | 0.021 | 0.747 | 0.945 | 0.00 | 0.000 | 0.000 | 0.769 | 58.00 | 0.044 | 0.740 | 0.935 |
| Uneven | 50 | 500 | 61.50 | 0.036 | 0.768 | 0.953 | 0.00 | 0.000 | 0.000 | 0.816 | 61.75 | 0.050 | 0.762 | 0.942 |

**STable** 3: **Performance comparison of static eQTL methods.** Performance of SPINE (static formulation), sc-dynamic-eqtl, and ti-scMR was evaluated using static eQTL simulations with 50 candidate SNPs per gene and two causal SNPs per causal gene under complete and uneven cellular-state sampling, with 25 or 50 donors and 250 or 500 cells per donor. Power is reported as a percentage (two decimal places); other metrics are reported as decimals (three decimal places).

| **Simulation scenario** | | | **SPINE** | | | | **sc-dynamic-eqtl** | | | | **ti-scMR** | | | |
|---|---|---|---|---|---|---|---|---|---|---|---|---|---|---|
| **Sampling** | **Donors** | **Cells per Donor** | **Power** | **FDR** | **MCC** | **AUROC** | **Power** | **FDR** | **MCC** | **AUROC** | **Power** | **FDR** | **MCC** | **AUROC** |
| Complete | 25 | 250 | 27.25 | 0.009 | 0.518 | 0.926 | 0.00 | 0.000 | 0.000 | 0.786 | 45.25 | 0.061 | 0.646 | 0.925 |
| Complete | 25 | 500 | 32.25 | 0.000 | 0.566 | 0.936 | 0.00 | 0.000 | 0.000 | 0.831 | 48.50 | 0.049 | 0.678 | 0.936 |
| Complete | 50 | 250 | 63.50 | 0.034 | 0.787 | 0.964 | 1.75 | 0.000 | 0.132 | 0.859 | 69.62 | 0.040 | 0.817 | 0.963 |
| Complete | 50 | 500 | 67.50 | 0.029 | 0.808 | 0.974 | 8.50 | 0.000 | 0.290 | 0.916 | 73.50 | 0.048 | 0.835 | 0.970 |
| Uneven | 25 | 250 | 14.50 | 0.000 | 0.379 | 0.895 | 0.00 | 0.000 | 0.000 | 0.715 | 24.00 | 0.047 | 0.471 | 0.881 |
| Uneven | 25 | 500 | 19.75 | 0.000 | 0.443 | 0.901 | 0.00 | 0.000 | 0.000 | 0.752 | 29.50 | 0.035 | 0.537 | 0.897 |
| Uneven | 50 | 250 | 53.75 | 0.023 | 0.722 | 0.944 | 0.00 | 0.000 | 0.000 | 0.768 | 52.75 | 0.056 | 0.703 | 0.936 |
| Uneven | 50 | 500 | 56.50 | 0.029 | 0.739 | 0.952 | 0.00 | 0.000 | 0.000 | 0.817 | 59.00 | 0.044 | 0.747 | 0.943 |

**STable** 4: **Chromosome-wise summary of genetic associations identified along the cardiomyocyte differentiation trajectory.** Significant eGenes and SNP-gene associations identified by SPINE, sc-dynamic-eQTL and ti-scMR Published discoveries from Popp et al.[6] are included for comparison.

| | Significant eGenes | | | | Significant SNP–gene associations | | | |
|---|---|---|---|---|---|---|---|---|
| **Chr.** | **SPINE** | **sc-dynamic-eQTL** | **ti-scMR** | **Popp et al.** | **SPINE** | **sc-dynamic-eQTL** | **ti-scMR** | **Popp et al.** |
| 1 | 9 | 0 | 39 | 5 | 72 | 0 | 264 | 61 |
| 2 | 8 | 0 | 36 | 2 | 180 | 0 | 320 | 31 |
| 3 | 4 | 0 | 17 | 5 | 107 | 0 | 145 | 44 |
| 4 | 6 | 0 | 12 | 4 | 58 | 0 | 126 | 20 |
| 5 | 6 | 0 | 23 | 2 | 109 | 0 | 61 | 15 |
| 6 | 6 | 0 | 21 | 1 | 320 | 0 | 299 | 1 |
| 7 | 8 | 0 | 30 | 4 | 40 | 0 | 320 | 16 |
| 8 | 7 | 0 | 15 | 0 | 37 | 0 | 204 | 0 |
| 9 | 5 | 0 | 24 | 0 | 75 | 0 | 137 | 0 |
| 10 | 1 | 0 | 16 | 1 | 121 | 0 | 240 | 19 |
| 11 | 10 | 0 | 23 | 7 | 243 | 0 | 240 | 254 |
| 12 | 6 | 0 | 29 | 7 | 78 | 0 | 256 | 182 |
| 13 | 3 | 0 | 10 | 0 | 36 | 0 | 81 | 0 |
| 14 | 6 | 0 | 18 | 1 | 133 | 0 | 149 | 3 |
| 15 | 5 | 1 | 11 | 0 | 48 | 1 | 84 | 0 |
| 16 | 4 | 0 | 12 | 1 | 69 | 0 | 81 | 18 |
| 17 | 11 | 0 | 13 | 4 | 224 | 0 | 34 | 30 |
| 18 | 3 | 0 | 7 | 0 | 38 | 0 | 29 | 0 |
| 19 | 8 | 0 | 15 | 0 | 500 | 0 | 233 | 0 |
| 20 | 2 | 0 | 10 | 1 | 37 | 0 | 66 | 11 |
| 21 | 3 | 0 | 5 | 2 | 53 | 0 | 41 | 4 |
| 22 | 3 | 0 | 8 | 0 | 54 | 0 | 34 | 0 |
| **Total** | **124** | **1** | **394** | **47** | **2,632** | **1** | **3,444** | **709** |

**STable** 5: **Chromosome-wise summary of genetic associations identified along the hepatocyte differentiation trajectory.** Significant eGenes and SNP-gene associations identified by SPINE, sc-dynamic-eQTL and ti-scMR. Published discoveries from Popp et al.[6] are included for comparison.

| | Significant eGenes | | | | Significant SNP–gene associations | | | |
| --- | --- | --- | --- | --- | --- | --- | --- | --- |
| **Chr.** | **SPINE** | **sc-dynamic-eQTL** | **ti-scMR** | **Popp et al.** | **SPINE** | **sc-dynamic-eQTL** | **ti-scMR** | **Popp et al.** |
| 1 | 10 | 0 | 155 | 8 | 154 | 0 | 1,232 | 69 |
| 2 | 12 | 1 | 118 | 2 | 372 | 1 | 974 | 6 |
| 3 | 10 | 0 | 103 | 0 | 241 | 0 | 1,035 | 0 |
| 4 | 10 | 0 | 71 | 3 | 134 | 0 | 736 | 82 |
| 5 | 12 | 1 | 77 | 5 | 180 | 3 | 815 | 56 |
| 6 | 7 | 0 | 69 | 2 | 492 | 0 | 1,234 | 20 |
| 7 | 18 | 0 | 91 | 1 | 269 | 0 | 1,329 | 3 |
| 8 | 6 | 0 | 68 | 4 | 52 | 0 | 769 | 25 |
| 9 | 11 | 0 | 67 | 2 | 123 | 0 | 436 | 6 |
| 10 | 4 | 0 | 53 | 0 | 143 | 0 | 345 | 0 |
| 11 | 9 | 0 | 94 | 2 | 179 | 0 | 916 | 3 |
| 12 | 8 | 0 | 100 | 3 | 83 | 0 | 967 | 150 |
| 13 | 6 | 0 | 37 | 0 | 45 | 0 | 352 | 0 |
| 14 | 11 | 0 | 49 | 1 | 291 | 0 | 526 | 1 |
| 15 | 11 | 0 | 45 | 2 | 154 | 0 | 229 | 9 |
| 16 | 14 | 0 | 70 | 2 | 115 | 0 | 490 | 5 |
| 17 | 23 | 1 | 75 | 1 | 506 | 1 | 317 | 1 |
| 18 | 1 | 0 | 42 | 2 | 2 | 0 | 217 | 2 |
| 19 | 11 | 1 | 121 | 0 | 69 | 1 | 644 | 0 |
| 20 | 1 | 0 | 41 | 0 | 31 | 0 | 325 | 0 |
| 21 | 5 | 0 | 20 | 3 | 128 | 0 | 147 | 30 |
| 22 | 3 | 0 | 40 | 1 | 104 | 0 | 341 | 4 |
| **Total** | **203** | **4** | **1,606** | **44** | **3,867** | **6** | **14,376** | **472** |
